# High-resolution dual phage-bacteria lineage tracking reveals coevolutionary dynamics

**DOI:** 10.64898/2026.12.20.775652

**Authors:** Sarshad Koderi Valappil, Milo Johnson, Isabella Murray, Hemaa Selvakumar, Denish Piya, Mohamad Alayouni, Flavien Maucourt, Britney Orihuela, Adam M. Deutschbauer, Simon Roux, Adam P. Arkin, Justin Meyer, Britt Koskella, Vivek K. Mutalik

## Abstract

Coevolution continually shapes the diversity of life in Darwin’s “entangled bank,” but the complex process of reciprocal selection is difficult to directly observe. To resolve these dynamics, we developed dual-barcoding technology and tracked 130,000 bacteriophage λ and 400 *Escherichia coli* lineages across 17 replicate coevolution experiments. Intense reciprocal selection rapidly generated ecological diversity, with bacterial lineages that differed in viral susceptibility coexisting for many generations. Remarkably, fluctuations in viral abundance were associated with bacterial lineages at frequencies as low as 0.001%, revealing a striking decoupling of ecological importance and relative abundance. When viruses evolved to exploit a new receptor, differences in bacterial susceptibility collapsed and selection among host lineages was abruptly reorganized. Our findings reveal the hidden ecological complexity generated by coevolution and suggest that evolutionary innovations are ecological regime-changing events that reorganize interactions and selection across populations.

---

Organisms evolve in a rapidly changing world. Perhaps nowhere is this more clear than in host-parasite associations, where each partner is repeatedly confronted with the evolution of the other. While the long-term importance of this antagonistic coevolution is well established, the underlying real-time population dynamics have rarely been directly observed (*1*–*6*). Work on the interaction between bacteria and their viral parasites, bacteriophages, has long been at the frontier of this field (*7*), with early studies providing both an experimental and modeling framework for understanding how two coevolving species can coexist, oscillate, or collapse (*1, 8, 9*). Subsequent experimental work has repeatedly deepened our appreciation for the complexity of coevolution, uncovering arms races (*10, 11*) as well as longer-term fluctuating selection with cycles of adaptation (*12, 13*).

While many of these modern studies have used whole-genome sequencing to connect genetic changes in coevolving partners to dynamical outcomes, this technology fails to resolve mutations in lineages below 1% frequency (*14*). DNA barcode lineage tracking directly addresses this observational gap by accurately measuring the frequency of thousands of independent lineages simultaneously at frequencies as low as 10^-6^ (*15, 16*). In this paper, we extend DNA barcoding methods to a member of the most abundant class of biological entities on the planet, bacteriophage, along with a barcoded host population.

We chose the well-studied bacteriophage λ and *Escherichia coli* system as an ideal testbed to resolve coevolutionary dynamics at lineage scale. In this system, *E. coli* typically evolves resistance by eliminating or reducing the expression of the phage λ receptor LamB, and λ often overcomes host resistance by evolving the ability to exploit a novel outer-membrane receptor, OmpF (*17*). Over a decade of research in this system has revealed considerable complexity underlying this seemingly simple coevolutionary arms race. Phage adaptation occurs surprisingly early, reshaping selection on bacterial populations before resistance becomes widespread (*18*). Cryptic genetic diversity persists for many generations, with previously rare lineages emerging to dominate populations later in coevolution (*19*). Moreover, evolutionary innovations in receptor use alter the architecture of phage-bacteria interaction networks (*20, 21*). Despite these advances, we have only begun to disentangle the complexity of coevolution, limited by our ability to simultaneously resolve the dynamics of both partners and their constituent lineages.

To observe and quantify these dynamics at scale, we measured the daily frequencies of approximately 130,000 viral and 400 bacterial barcoded lineages across 17 independent, 30-day coevolution experiments (**Fig. 1A**). By tracking both partners at lineage resolution across cellular pellet and liquid lysate fractions, we exposed the rapid and often hidden subpopulation dynamics that govern host-parasite coevolution.

## A lineage-tracking system for coevolutionary dynamics

We generated an ancestral barcoded *E. coli* library by using the BarTn7 transposon system to integrate unique barcodes into the *att*Tn7 locus of individual cells (*22*). We barcoded phage populations using BarLOM, a system we engineered to insert unique sequences into the nonessential *lom* locus of the λcI26 genome (*23, 24*). Residual wild-type phages were eliminated via LbCas12a-based CRISPR counter-selection to ensure complete barcode retention across the viral library (see Methods). We started 17 independent replicate coevolution lines with both host and phage barcoded libraries alongside 3 phage-free barcoded host control populations.

Every 24 hours for 30 days, we propagated 1% of each culture into fresh LB (see Methods). At each passage, we isolated both the cellular pellet and liquid lysate fractions for genomic DNA extraction. We sequenced barcodes from both fractions daily in each replicate (**Fig. 1C-D**), and performed whole-population, whole-genome sequencing on pellet samples at seven time points for six focal populations. Because phage DNA is present in the pellet fraction and phage lineage frequencies correlate closely between the lysate and the pellet fractions (**Fig. S1**), we used this sequencing data to track mutations in both the phage and *E. coli* populations (**Fig. 1E-F**, see also **Fig. S2-3**).

**Fig. 1.**
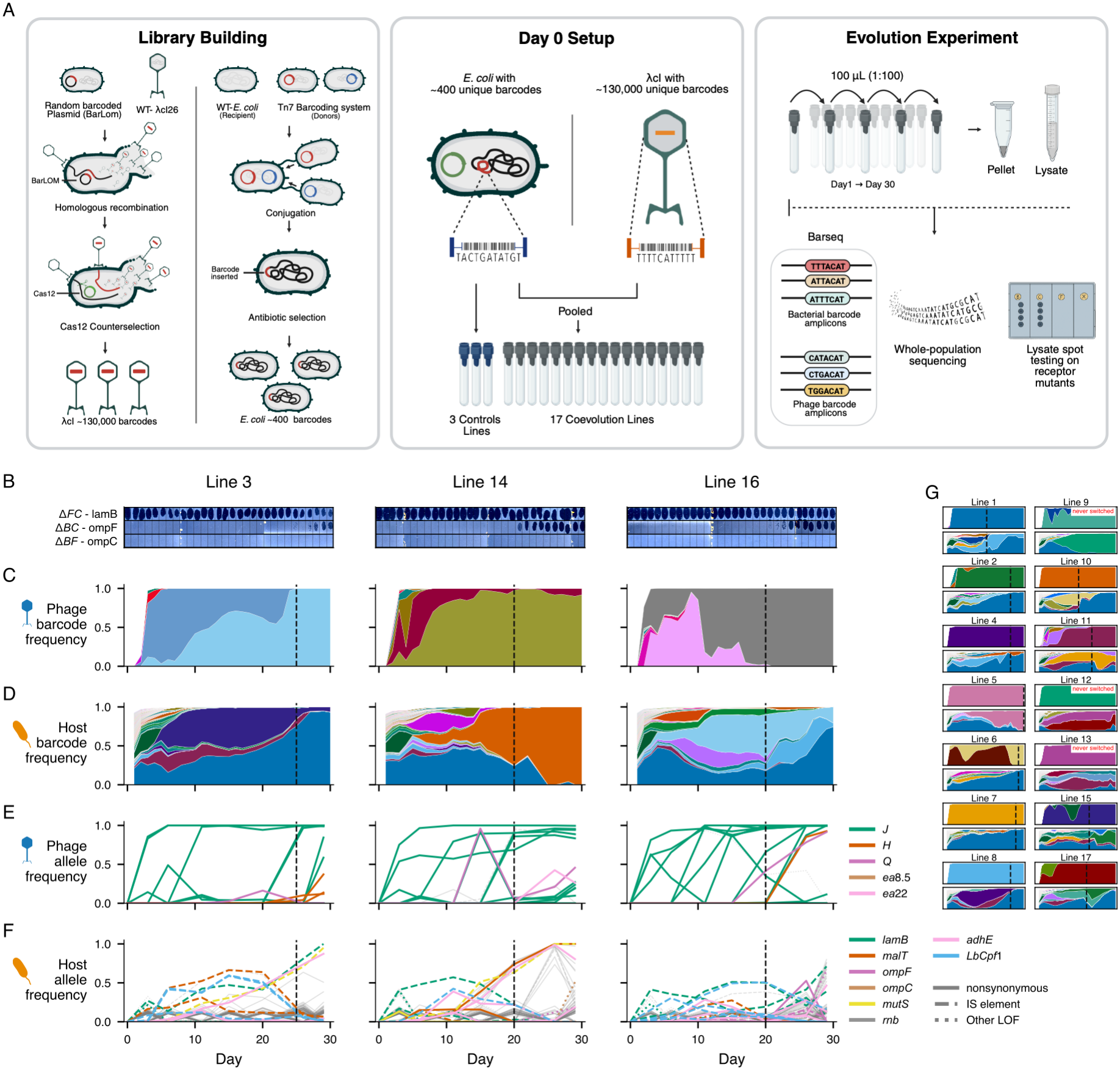
Dual-barcoding and multimodal experimental data from 17 parallel phage-bacteria coevolution lines. **(A)** Graphical overview of the project. **(B)** Phage spotting assays on three hosts *E. coli* K-12 strains (Δ*lamB*Δ*ompF*, Δ*lamB*Δ*ompC*, Δ*ompC*Δ*ompF)*. Receptor usage in each dual mutant is identified. **(C-D)** Stacked frequency of barcoded phage and *E. coli* lineages, respectively, for three representative coevolution replicates. Frequencies for phage are from lysate barcode sequencing and frequencies for *E. coli* are from pellet barcode sequencing. **(E-F)** Mutation frequencies identified in the phage or *E. coli* genome, respectively, from whole-population sequencing of pellet samples. **(G)** Stacked frequencies of phage (top) and *E. coli* (bottom) barcoded lineages for the remaining 14 evolution replicates. Dashed vertical lines represent the day on which the OmpF-binding phenotype was first observed.

### Phenotypic shifts in host range

To determine how reproducibly phage populations evolved novel receptor use, we monitored host range daily throughout the 30-day coevolution experiment using spot assays against a panel of isogenic *E. coli* K-12 strains retaining only one potential λ receptor (LamB, OmpF, or OmpC) or combinations thereof (see Methods, **Fig. 1B**). This panel allowed us to classify the receptor usage of each phage population at every time point. Fourteen of the 17 coevolution lines evolved the ability to infect *E. coli* through OmpF, a key phage innovation that has been extensively documented (*17, 25, 26*), whereas three lines (Lines 9, 12, and 13) remained restricted to LamB throughout the experiment (**Fig. 1G**). Additionally, Line 14 transiently gained the ability to infect through OmpC, detectable by very faint clearance on a spot assay between Days 23 and 28 (see **Fig. S4**). Expanded multimodal data for all other focal lines is given in **Fig. S5-S8**.

### Rapid selective sweeps in the early stages of coevolution

To quantify per-lineage selective dynamics, we measured the daily log-fold change of barcode lineage frequencies using the median barcode log-fold change as a reference (**Fig. 2A-C**) and tested whether lineage fitness differed from this reference using a modification of the method used in Levy et al. (*15*) (see Methods). We report per-day log-fold change for each lineage rather than selection coefficients (s) here for three reasons: 1) the number of generations elapsed in a single day is poorly defined in an experiment with phage-mediated cell death (hosts) and varying population sizes and offspring numbers (phage), 2) because of high mutation rates and large lineage population sizes, our lineages may contain multiple genotypes, and 3) strong selection drives ancestral lineages to extinction quickly.

**Fig. 2.**
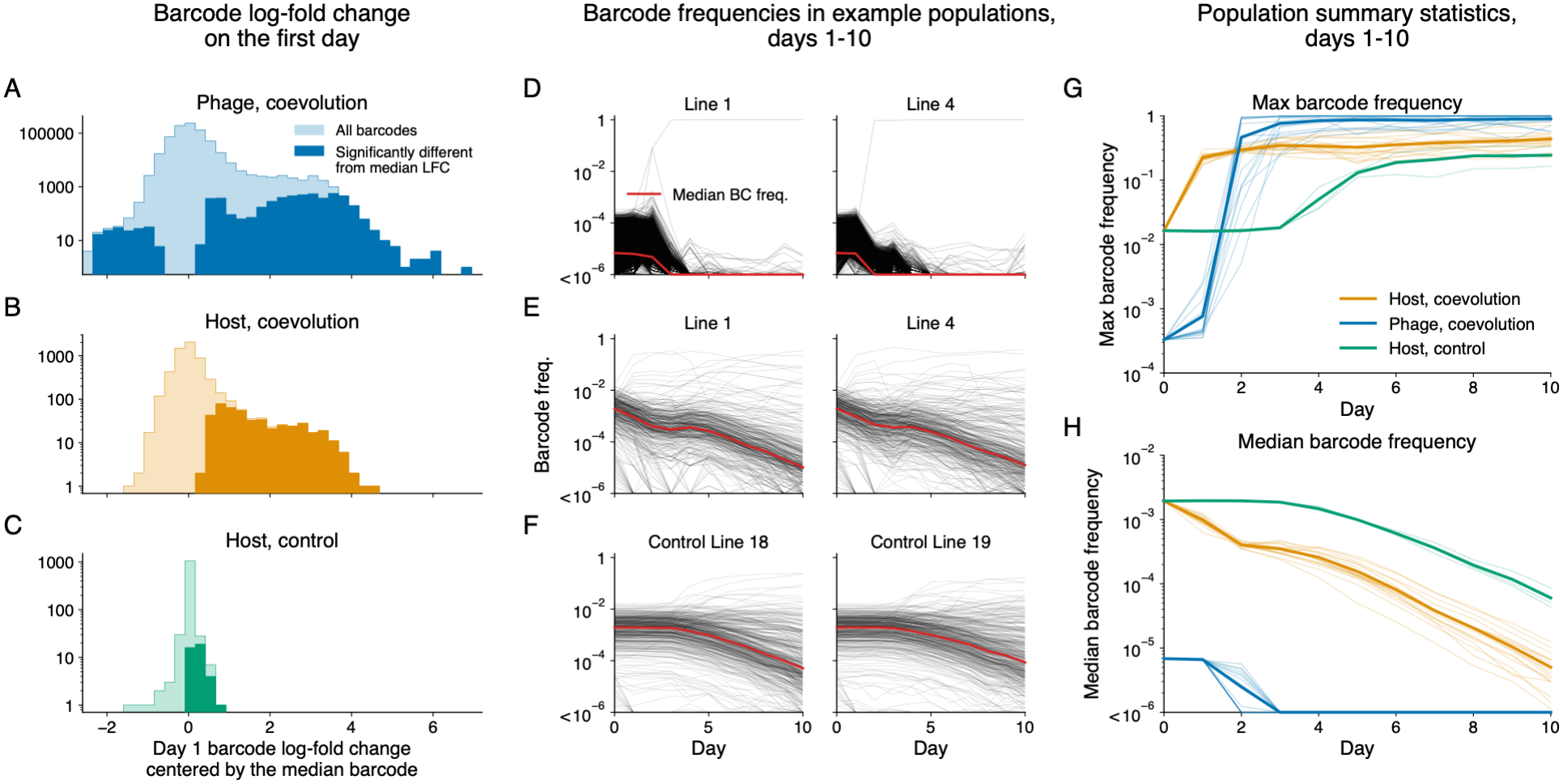
Rapid coevolutionary dynamics in the first few days. **(A-C)** Each panel shows the combined distribution of log-fold change in barcode frequency for all barcoded lineages represented by more than 10 reads at the end of day 1 in the coevolving phage populations, the coevolving host populations, and the control host populations, respectively. All values are centered by the median barcode log-fold change. The distributions shown in bold represent barcoded lineages whose log-fold change is significantly different from the median barcode log-fold change (see Methods). **(D-F)** Each plot shows the log-scaled frequencies of barcoded lineages in two example populations, with the median barcode frequency plotted in red. **(G)** The maximum barcode frequency over the first ten days, with the mean across populations plotted for each treatment. **(H)** The median barcode frequency over the first ten days, with the mean across populations plotted for each treatment.

**Fig. 3.**
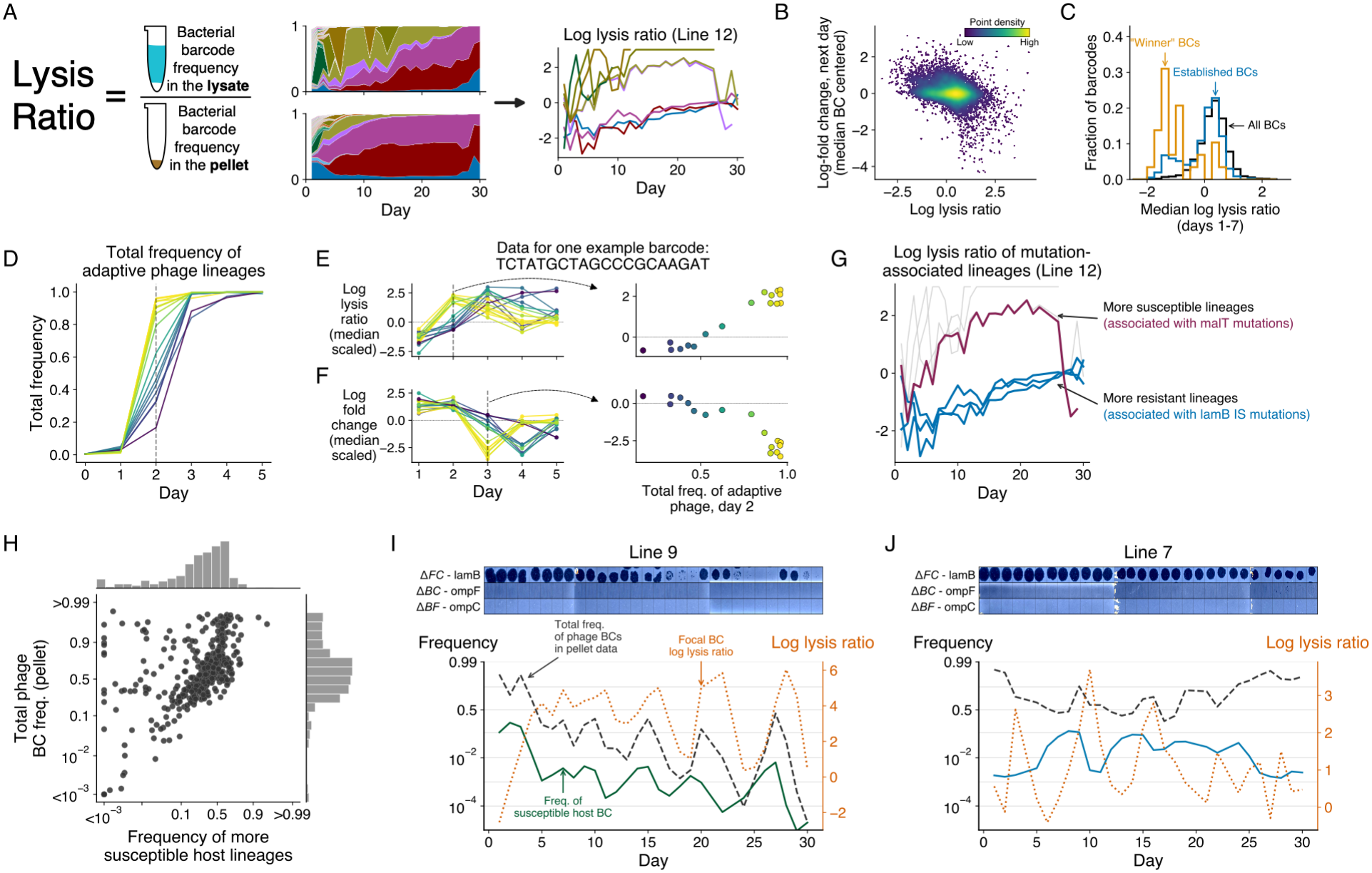
Phage population dynamics are commonly driven by susceptible subpopulations. **(A)** We calculate the lysis ratio for each barcoded host lineage as the ratio between its frequency in the lysate and its frequency in the pellet, under the assumption that most of the reads in the lysate are derived from DNA from lysed cells (see SI). **(B)** Log-fold change (centered by the median barcode log-fold change) for each host barcode on each of days 2-6 plotted as a function of the log of the lysis ratio for that barcode on the previous day (*p* < 10^-6^). **(C)** Histograms of the median log lysis ratio of each host barcode (BC) in each population for “winner” barcodes (>10% frequency on day 30), “established” barcodes (median frequency of at least 10^-4^ on Days 7-14, inclusive, see Methods), or all barcodes. **(D)** The total frequency of adaptive phage lineages over time in each population, colored by that value on day 2. **(E)** Example data for a barcoded lineage with a pre-existing mutation that becomes less fit after a phage sweep. The left plot shows its log lysis ratio over time, and the right plot shows its log lysis ratio on day 2 as a function of the total frequency of adaptive phage lineages on day 2. Each line and each point represents a population, colored by the total frequency of adaptive phage lineages on day 2. **(F)** Log-fold change data for the same focal barcode, as in (E). The right plot shows the log-fold change on day 3 as a function of the total frequency of adaptive phage lineages on day 2 (*p* < 10^-6^). **(G)** The same log lysis ratio data as in (A) but colored according to putative mutation assignments based on frequency correlations (see Methods, **Fig. S10). (H)** The correlation between the frequency of more susceptible host lineages (defined as those with a median log lysis ratio difference from the dominant lamB-mutated barcode of more than 1 on days 5-10) and the total phage barcode frequency in the pellet data (a proxy for phage abundance). Marginal distributions are shown for each axis. **(I-J)** Two examples of oscillatory patterns in total phage frequency in pellet data (dashed black line), the frequency of a focal barcode (colored lines), and the log lysis ratio of that barcode (orange dotted line). Note that data from days 21 and 23 (Line 9) and days 4, 20, and 23 (Line 7) were excluded and are not plotted here. Phage spotting assays are shown to emphasize that the total phage barcode frequency in pellet data is a reasonable proxy for phage abundance in Line 9.

On the first day of the experiment, most phage and host barcoded lineages behaved like the median lineage, whereas a subset of lineages, which may have carried pre-existing mutations when the experiment began, rose sharply in frequency. In the no-phage control, a small group of beneficial lineages exhibited log-fold changes of up to 0.68 (corresponding to s ≈ 0.1, **Fig. 2C**), which aligns with results from previous single-species experiments (e.g. Levy et al. (*15*)). In contrast, we observed extremely strong selection on the first day of the experiment in coevolving phage and host populations, with log-fold change values over 6 times higher (**Fig. 2A-B**). The small tail of phage lineages with significantly negative log-fold change values in **Fig. 2A** may represent lineages that acquired mutations that are deleterious in the specific environmental context of the coevolution experiment.

In phage populations, 1-5 lineages typically swept to high abundance on the second or third day of the experiment, causing the median phage barcode frequency to plummet to zero (**Fig. 2D,G**). In the host coevolution treatment, the median host barcode frequency fell quickly over the first two days, consistent with strong selection, then leveled out on day 3 before declining again (**Fig. 2E-H**). This pattern is consistent with most host lineages gaining a beneficial phage resistance mutation by day 3. Simulations using selection coefficients derived from our data along with published mutation rates confirm that this trajectory matches theoretical expectations for this system, and the total frequency of unique mutations in *lamB* and *malT* (the canonical targets of adaptation under phage λ exposure) exceeded 70% across all six sequenced populations on day 3 (**Fig. S9**, see Methods). Together, these data demonstrate rapid adaptation of both the phage and host populations during the first three days of coevolution.

### Coevolutionary dynamics revealed by the log lysis ratio

Our experimental design allowed us to test for differences in host and phage lineage frequencies between the pellet (presumably mostly bacterial cells and actively infecting phages) and lysate (presumably mostly free phage and lysed cells) fractions. While phage barcode frequencies were nearly identical between the two, as would be expected under active infection of cells, bacterial barcode frequencies differed substantially, in agreement with the hypothesis that much of the bacterial DNA in the lysate originates from lysed cells (**Fig. S1**). Based on this observation, we defined the “log lysis ratio” by comparing a host barcode’s frequency in the lysate to its frequency in the pellet (**Fig. 3A**). Using data from the first five days, when host barcode diversity remained high, we found that the log lysis ratio predicted subsequent changes in host barcode frequency. Lineages experiencing higher lysis rates at one time point were more likely to decline in frequency the next day (**Fig. 3B**, *p* < 10^-6^, *R*^*2*^ = 0.11). Furthermore, the host barcodes that established during the second week, or ultimately persisted at day 30, typically exhibited a lower log lysis ratio during the first week of coevolution (**Fig. 3C**). These data indicate that strong early resistance to infection was a primary determinant of long-term success in the coevolving host populations, though a small subset of the eventual winners initially displayed a higher log lysis ratio.

We also used the log lysis ratio to measure rapid coevolutionary dynamics. As described above, phage populations experienced selective sweeps on day 2 or 3 (**Fig. 3D**). This difference in timing of the phage selective sweep, summarized by the total frequency of adaptive phage lineages (those called as beneficial relative to the median lineage) over time, has important implications for selection pressures on host lineages. We can see these effects by focusing on individual host lineages that carried a pre-existing beneficial mutation and therefore exhibited high log-fold change values on days 1 and 2 in all populations. On days 2 and 3, the log lysis ratio for these lineages spiked concurrently with phage selective sweeps, and on the day after a phage sweep, their log-fold change dropped significantly below the median lineage (**Fig. 3E-F, Fig. S11**). The log-fold change then recovered to near the median level. This recovery suggests that the initially beneficial pre-existing mutation is not fixed within the lineage and that after a sharp change in the initial mutation’s selective effect associated with the phage sweep, another mutation outcompeted it within the lineage. These patterns of rapidly changing selection pressure consistently aligned with the days following a sweep in the phage population, demonstrating that the first step of phage adaptation quickly altered the effects of some host mutations.

### Longer-term eco-evolutionary dynamics

After the initial burst of selective sweeps, multiple host lineages persisted for weeks in every population, with log lysis ratios that remained surprisingly stable. Using putative associations between mutations and barcodes based on frequency correlations (see Methods, **Fig. S10**), we found that lineages carrying a *malT* mutation or an in-frame deletion in *lamB* consistently exhibited higher log lysis ratios (were more susceptible) than lineages carrying a *lamB* insertion sequence (IS) mutation (**Fig. 3G, Fig. S12**). This observation agrees with prior work showing leaky expression of *lamB* in strains with *malT* mutations (*17, 27*).

To test whether susceptible subpopulations were the primary resource sustaining phage populations, we defined “more susceptible” lineages as those with a log lysis ratio higher than a common reference lineage carrying a pre-existing *lamB* IS insertion on days 5-10 (see Methods). Despite this imperfect characterization of susceptibility, we found that the total frequency of more susceptible lineages was a strong predictor of the total phage barcode frequency in the pellet, a proxy for phage abundance, before OmpF binding was observed (**Fig. 3H**, p<10^-6^). After phage evolved to bind OmpF, differences in susceptibility shifted and this relationship largely broke down (**Fig. S13**).

A striking example of the interaction between a susceptible host lineage and the entire phage population is shown in **Fig. 3I** (**Fig. S5**). As hypothesized by early theoretical models (*1, 8*), we observed paired oscillations between a rare, declining host lineage and a declining phage population. This pattern underlies cryptic cycles, in which one member of a parasite-host or predator-prey relationship undergoes large amplitude fluctuations in abundance while the other population remains relatively constant (*28, 29*). In this example, a lineage oscillating around frequencies of 10^-5^-10^-3^ appears to have driven oscillations in the phage population that were visible even in undiluted spotting for plaques. This lineage was associated with a pre-existing 18 bp in-frame deletion in *lamB*, though it may have acquired secondary mutations later in the experiment. Its log lysis ratio oscillated alongside phage density and remained high throughout this period, demonstrating that this lineage was continuously lysed more than the rest of the host population, with peaks in log lysis ratio occurring just after peaks in phage density. **Fig. 3J** shows another example of a more susceptible host lineage whose frequency and log lysis ratio fluctuated over the course of the experiment. The changes in phage abundance, as measured by the total frequency of phage barcodes in the pellet data, were less dramatic in this case (**Fig. S7**). These dynamics could also be indicative of classical negative frequency dependent selection (*30*), where phage adaptation to one lineage decreases its frequency while shifting the phage population toward infection of a different host lineage.

### Signatures of the receptor-switch innovation in the host population

This dataset enabled us to link high-resolution barcode frequency and log lysis ratio data to a well-documented evolutionary innovation in phage λ: the transition to using the OmpF receptor. In **Fig. 4**, we show the population-level response to this switching event through example populations (Panels A-C) and summary statistics across all 14 switching populations (Panels D-G). When phage gained the ability to use OmpF, their abundance, as measured by the total frequency of phage barcodes in the pellet, spiked (**Fig. 4D**). At the same time, variation in log lysis ratios tended to collapse, meaning host lineages that were more or less susceptible before the transition had similar susceptibilities afterward (**Fig. 4E**). Variation in host lineage fitness, as measured by log-fold change, spiked briefly during the switch (**Fig. 4F**) and these lineages tended to change their log-frequency slopes more in the days after the switch (**Fig. 4G**). This collapse of variation in susceptibility combined with a release of variation in fitness suggests that susceptibility is only one component of host fitness in this experiment. Indeed, individual trajectories of log lysis ratios and host lineage frequencies over time show that more susceptible barcodes were sometimes as fit as or more fit than resistant lineages during the middle of the experiment (**Fig. 4A-C**, for instance the purple and green lines in panel A and C, respectively, see **Figs. S4-8** for more examples).

**Fig. 4.**
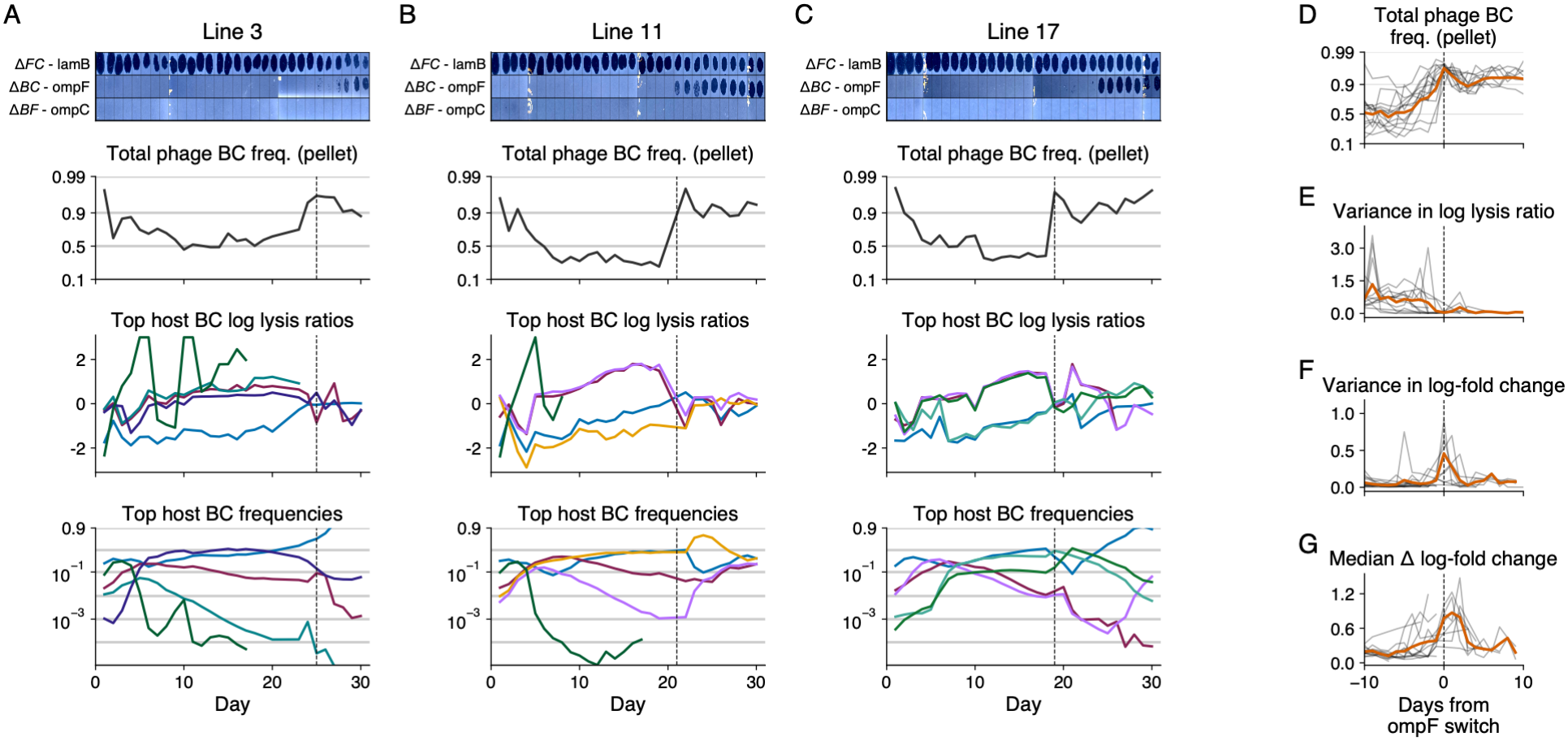
A phage receptor switch innovation increases phage density, reduces host differences in susceptibility, and leads to shifts in host lineage frequency. **(A-C)** Data from Lines 3, 11, and 17. In each panel, from top: phenotypic phage host range data as shown in Fig. 1B, the total frequency of phage barcodes in pellet data over time (a proxy for phage abundance, plotted on a logit scale), the log lysis ratios through time for the five most abundant barcodes, and the frequencies of those barcodes through time (also on a logit scale to emphasize changes in the high-frequency range). **(D)** The total phage barcode frequency in the pellet data (a proxy for phage abundance) over time for each population in which an OmpF receptor switch was observed. In panels (D-G), the x axis represents days from the first observation of plaques on a Δ*lamB*Δ*ompC* host. **(E)** The variance in the log lysis ratio of host barcodes over time in OmpF-switching populations (calculated using inverse-variance weighting, among barcodes with at least 30 reads in both the lysate and the pellet data). **(F)** Variance in the log fold change of host barcodes over time in OmpF-switching populations (calculated using inverse-variance weighting, among barcodes with at least 30 reads in the pellet data at both timepoints). **(G)** The median change in log fold change between the previous interval and the current interval among all host barcodes with at least 30 reads in all three timepoints, plotted over time in OmpF-switching populations.

### The genetic basis of phage adaptation

To determine the genetic basis of phage adaptation, we sequenced complete genomes from whole-population samples of all 17 evolving populations at the end of the experiment. As in previous work, most observed mutations occurred in the tail fiber protein J, with specific amino acid changes arising in parallel across populations (*17, 19*). In Line 12 and Line 14, we also detected recombination events with host prophages, an innovation likely involved in OmpC receptor use. We detail these genetic changes in the supplementary materials (**Fig. S14**).

## Discussion

Barcode lineage tracking enables us to observe microbial dynamics in the low-frequency domain, measuring the effects of thousands of mutations as they arise within a population (*15, 16*), quantifying population bottlenecks in natural systems (*31*), and tracing the fates of cells in cancer models (*32*). Here, we extended this method in three ways. First, we created a diverse, neutrally-barcoded population in a member of the world’s most abundant biological entity, phage. Second, we tracked phage coevolutionary dynamics alongside a barcoded *E. coli* host population. And third, by comparing host barcode frequencies in the lysate and the pellet, we demonstrated that barcode lineage tracking can quantify the susceptibility of hundreds of lineages to phage lysis over time.

Early work in the phage λ-*E. coli* system hypothesized that hosts evolve resistance first (*17*), but an updated model posited that phage adapt first, applying pressure on the host to evolve resistance mutations (*18*). Here, we have shown that selection is extremely strong on both the host and phage populations on the first day of the experiment, resulting in rapid proliferation of beneficial mutations. The difference between phage populations, in which a single lineage often swept, and bacterial populations, in which multiple lineages usually persisted to the end of the experiment, is likely due to a difference in the genetic target size of adaptation. While the most beneficial phage mutations are rare mutational events (single SNPs or combinations of single SNPs), the most beneficial host mutations in our experiment appear to be IS insertions or other loss-of-function mutations in *malT* or *lamB*, which occur frequently, rise to high frequency simultaneously, and coexist for weeks.

This common coexistence of lineages adds support to a large body of work identifying coevolution as a driver of ecological diversity (*7*), and the observation that some lineages are maintained below 1% frequency provides a potential mechanism for leapfrog dynamics, in which a previously undetected lineage supplants a common one later in evolution (*19*). We find that these coexisting host genotypes often vary in their susceptibility to phage lysis, and that susceptibility is not the only component of fitness, particularly later in evolution when more susceptible lineages are sometimes more fit than their resistant counterparts. Both costs of resistance and growth-related mutations are likely to be playing a role here, and previous work shows that environmental factors such as nutrient availability can alter these fitness components and strongly impact coevolutionary dynamics (*13*). Unlike in previously proposed leaky-resistance models (*33*), the susceptible subpopulations here are not continuously produced from resistant lineages, a discrepancy that may be related to the genetic mechanism of resistance mutations in our experiment (largely gene-inactivating IS element insertions).

Our observation of Lotka-Volterra-like oscillations between a low-frequency, high-susceptibility host lineage and the phage population, both of which appear to be heading towards extinction, provides a high-resolution view into a phenomenon originally observed in classic chemostat studies (*1*). In both experimental and natural systems, these oscillations can drive cryptic cycles, in which abundance dynamics in one species are governed by the abundance of a rare lineage within a closely interacting species (*28, 29*). Barcode lineage tracking provided us the rare opportunity to observe these typically cryptic lineage dynamics in low frequency domains. Paired oscillations provide a striking example of the dependence between the phage population and susceptible host lineages, but we found that this effect was also common in populations without oscillatory dynamics. Low phage abundance consistently coincided with a low frequency of one or more susceptible host lineages (Fig. 3H). Understanding what determines species abundance is a long-standing goal of ecology (*34, 35*) and a practical aim of epidemiological and environmental intervention (*36, 37*). Together with previous work (*28*), this result suggests that low-frequency “keystone genotypes” may commonly drive ecological interactions and that higher genetic resolution within species can substantially improve our ability to understand and predict abundance dynamics among interacting species.

Our data also suggest that it may be possible to define a dynamical signature of evolutionary innovation in an ecological system. Whenever phage evolved the ability to use OmpF as a receptor, we observed a repeatable pattern: phage abundance spiked, variance in susceptibility dropped, and host lineage fitness shifted. We observed this same pattern around day 26 in Line 12, a population where phage did not evolve an OmpF receptor switch, but where another genetic innovation, recombination with a host prophage, was observed on day 30 (see Supplementary Text, **Fig. S14, Fig. S15**). Future studies using these tools can test the generality of these patterns, potentially using them to detect or measure the eco-evolutionary consequences of genetic innovations in real time. More broadly, this data demonstrates that evolutionary innovations fundamentally and immediately reorganize the ecology and evolution of ecosystems.

Multi-species barcode lineage tracking provides us with the ability to test the generality of these results in more complex communities, measuring lineage-scale dynamics as variation in resistance and infectivity emerges in real time. Ultimately, this method can scale our ability to observe and understand the stochastic process of coevolutionary diversification, which will be critical for designing stable phage interventions and predicting outcomes in natural microbiomes, industrial bioprocesses, and clinical phage therapy (*38, 39*).

## Data availability

All analysis code (https://github.com/mjohnson11/LambdaEvo_code) and data (https://zenodo.org/records/25458865) is available online. An interactive browser for the data is available at https://lambdaevobrowser.netlify.app/.

## Acknowledgements

This work conducted by ENIGMA-Ecosystems and Networks Integrated with Genes and Molecular Assemblies (http://enigma.lbl.gov), a Science Focus Area Program at Lawrence Berkeley National Laboratory is based upon work supported by the U.S. Department of Energy, Office of Science, Office of Biological & Environmental Research under contract number DE-AC02-05CH11231.

This material by the Biopreparedness Research Virtual Environment (BRaVE) Phage Foundry at Lawrence Berkeley National Laboratory is based upon work supported by the U.S. Department of Energy, Office of Science, Office of Biological & Environmental Research under contract number DE-AC02-05CH11231. The work conducted by the U.S. Department of Energy Joint Genome Institute (https://ror.org/04xm1d337), a DOE Office of Science User Facility, is supported by the Office of Science of the U.S. Department of Energy operated under Contract No. DE-AC02-05CH11231.

We used AI tools (Gemini (Google) and Claude (Anthropic)) to aid in data exploration, analysis, and data visualization. All AI-assisted code was reviewed and edited by the authors, who take full responsibility for the data, code, analyses, and conclusions presented in this study.

