## Supplementary Materials for "High-resolution dual phage-bacteria lineage tracking reveals coevolutionary dynamics"

†Equal contribution
* Corresponding author: vkmutalik@lbl.gov


**The PDF file includes:**

Materials and Methods

Supplementary Text

Figs. S1 to S23

Tables S1 to S3

References

#### Materials and Methods

1. Bacterial strains and phages
2. Bacterial and phage barcoding
   a. Preparation of barcoded bacterial communities
   b. Construction of BarLOM Plasmids for λcI26
   c. Enrichment of barcoded λcI26 communities using LbCas12a-Based Selection
3. Evolution Experiment
   a. Determining OmpF switch days
   b. DNA extraction
4. Whole genome sequencing and data analysis
   a. Ancestral references
   b. Mutation calling
   c. Homologous segments and recombination
5. Barcode sequencing data analysis
   a. BarSeq of Phage and Bacterial samples
   b. Barcode assignment
   c. Exclusion of samples and barcode observations
   d. Identifying sweeps in phage and host coevolution populations
   e. Identifying lineages with significantly different fitness than the median barcode
6. Calculating daily population summary statistics
7. Calling putative barcode-mutations associations
8. Plasmid integration during barcoding

#### Supplementary Text

1. Nucleotide-level parallelism during phage adaptation and the genetic determinants of OmpF binding
2. Rare recombination events restore an ancestral phenotype
3. Phenotypic screening of phage isolates on host knockout strains
4. Tracking changes in barcode diversity through time

### Materials and Methods

##### Bacterial strains and phages

The phage λ strain that we used is λ*cI26* (Meyer Lab, UCSD) and was used in prior studies (*17*). λ*cI26* is strictly lytic because of a deletion that causes a frameshift in the *cI* gene, a repressor required for the phage to switch into the lysogenic mode. λ*cI26* also carries a 5996 bp deletion that truncates the side tail fiber gene *stf* and deletes the tail fiber assembly gene *tfa* along with the *b2* region (*17*). We utilized *E. coli* strain NEB 10-beta (a DH10B derivative) as a host in the evolution experiment. To assay phage receptor use, we used a panel of isogenic *E. coli* K-12 strains carrying pairwise deletions of the outer-membrane receptor genes Δ*lamB*Δ*ompF*, Δ*lamB*Δ*ompC*, Δ*ompC*Δ*ompF* and Δ*lamB*Δ*ompC*Δ*ompF*, alongside wild-type BW25113 as a control, as described earlier (*21*). All *E. coli* strains, plasmids, and primers used in this study are listed in **Tables S1-3**.

#### Bacterial and phage barcoding

##### Preparation of barcoded bacterial communities

For a full list of plasmids used for barcoding host bacteria in this study, along with details about their construction refer to Herbert and Deutschbauer (*22*). We used pRH90, a two-pot BarTn7 delivery vector in which a 20 bp random barcode library and a kanamycin-resistance cassette lie between the Tn7 arms. The transposase is encoded separately on the helper plasmid pTNS2. The pRH90 library was electroporated into a DAP auxotrophic *E. coli* DATC conjugative donor strain and cultured overnight at 37°C in 50 mL of LB media supplemented with carbenicillin and DAP. The resulting donor library was divided into 1 mL aliquots, mixed with 15% glycerol, and stored at -80°C.

For each conjugation, we inoculated the entire 1 ml aliquot of the donor library into LB supplemented with Carbenicillin (50 µg/mL) and DAP (0.3 mM), a second DATC donor carrying pTNS2 into LB supplemented with Carbenicillin (50 µg/mL) and DAP (0.3 mM), and E. coli NEB 10-beta carrying the LbCas12a plasmid (the recipient) into LB supplemented with chloramphenicol (30µg/mL). We grew these cultures to approximately mid-log phase, washed them three times in LB without antibiotics, and mixed them in a 1:1:1 ratio based on OD600 (1 OD of each was used in the conjugation, in a final volume of 100 µL). The 100 µL mixture was spotted on an LB agar plate containing DAP and incubated at 30°C for 16 hours. The following day, the conjugation mix was scraped off and replated onto the recipient medium containing LB with chloramphenicol (30µg/mL) and kanamycin (100 µg/mL), omitting DAP.

The integration of the Tn7 transposon was confirmed through PCR using primers (pFab3200 and pfab3201) that anneal to the 3’ end of the recipient-specific *glmS* gene and approximately 100 bp downstream of *glmS* (*22*). Once Tn7 insertion and localization were validated, barcoded communities were pooled by plating the conjugation mixture as previously described and scraping the desired number of colonies into 50 mL of recipient medium supplemented with chloramphenicol (30µg/mL) and kanamycin (100 µg/mL). The number of uniquely barcoded strains was verified using BarSeq (*40*). Multiple glycerol stock aliquots were prepared for future experiments.

#### Construction of BarLOM Plasmids for λ*cI26*

We designed a system to insert a DNA barcode into the *lom* locus, a nonessential region of the phage λ genome that tolerates insertions without disrupting the phage life cycle (*23*, *24*). To construct the BarLOM (pFAB5615) vector backbone, a medium-copy LOM vector was ordered from Twist Bioscience. This backbone includes a chloramphenicol resistance cassette and the p15A origin of replication. It is flanked by arm regions that are complementary to the LOM arm sequences of the λ*cI26* genome, with a centrally positioned barcoding region (Bar40) consisting of a 40 bp sequence followed by the left arm complementary region of the LOM gene.

Two primers were also ordered from IDT: the FWbar1 primer (oFAB3137), which binds upstream of Bar40 and has an overhang of random 20N barcodes that incorporate a central 'CAT' sequence (5'-NNNNNNNNCATNNNNNNNNN-3'), and the RVbar2 primer (oFAB3099), which binds to the reverse complementary end region of Bar40. The barcode was introduced into the backbone using inverse PCR by using FWbar1 and RVbar2. The resulting product was treated with DpnI for 1 hour at 37°C to eliminate residual template plasmid, purified using a Zymo DNA Clean and Concentrator Kit (Cat. #D4004) and ligated overnight at 16°C using T4 DNA ligase (NEB #M0202).

The ligated product was then transformed into ElectroMAX DH10B Cells (Thermofisher). After a 1-hour recovery, 10 µL of the transformation was plated to estimate transformation efficiency, while the remaining culture was inoculated into 500 mL of LB supplemented with chloramphenicol (30µg/mL) and grown overnight. The final barcoded construct was confirmed by whole plasmid sequencing to verify barcode diversity and construct integrity. The library was stored in 15% glycerol at −80°C.

Once barcode diversity was confirmed, the cells were infected with λ*cI26* phage at a multiplicity of infection (MOI) of 0.1. The phage were enriched over 6 hours, after which the resulting lysate was filtered and stored for downstream enrichment. The phages obtained from enrichment had a mixed population of barcoded and escaped wild type.

#### Enrichment of barcoded λ*cI26* communities using LbCas12a-Based Selection

To remove wild-type phages from the population after recombination, the phages were enriched in *E. coli* NEB 10-beta carrying the LbCas12a plasmid (pFAB5617).

The plasmid system that encodes the nuclease-active LbCas12a has been described in previous studies (*23*). For LbCas12a targeting non-barcoded phages, two spacers designed to target a specific 100 bp l*om* region which has been replaced with a barcode were incorporated into the CRISPR array using Golden Gate assembly.

Each 5 μL reaction contained 0.5 μL of ATP (NEB), 0.5 μL of DTT (1 mM final concentration), 0.5 μL of 10× CutSmart Buffer (NEB), 0.375 μL of BbsI (NEB), 0.125 μL of T4 Ligase (NEB), 20 fmol of the CRISPRi plasmid, and 100 fmol of the spacer duplex (0.2 μL of the working stock of the spacer duplex, oFAB3115, oFAB3116, oFAB3117, oFAB3118). The reaction was cycled between 37°C and 20°C for 5 minutes at each temperature for a total of 30 cycles and was then heat inactivated at 80°C for 20 minutes.

The Golden Gate assembly mixture was transformed into competent *E. coli* 5-alpha cells (NEB) according to the manufacturer’s recommendations and selected by plating on LB agar in the presence of the appropriate antibiotics. Successful insertion into the plasmid backbone was verified by whole plasmid sequencing, and after confirming the plasmid, it was transformed into NEB 10-beta for phage enrichment.

The phage stock was appropriately diluted and plated on a lawn of NEB 10-beta carrying the plasmid using the confluent lysis plating method. Plaques were scraped from the lawn, and the insertion of the DNA barcode was verified by PCR amplification of the junction followed by Sanger sequencing. The phages were further screened and enriched again if wild-type populations were identified during sequencing.

#### Evolution Experiment

Bacteria and phages were cultured together in 30 ml test tubes, each containing 10 ml of modified Tris LB medium (*18*). We established 17 independent coevolving lines, each inoculated at a multiplicity of infection (MOI) of 1 with approximately $10^6$ phage and bacterial cells, alongside 3 phage-free control tubes seeded with bacteria alone (**Fig. 1**, **Fig. S16**).

Each tube was incubated for 24 hours at 37°C and agitated at 120 rpm. After 24 hours, a 100-µl sample of the community was transferred to a test tube containing 9.9 ml of fresh medium. The initial experiment lasted 30 days. We preserved 1 ml of microcosm from each line every 24 hours by adding glycerol (15% by volume) to the cultures, which were then frozen at –80°C.

#### Determining OmpF switch days

Each day, each sample was tested for the presence of phages capable of exploiting a new receptor by plating a subsample (2 µL) onto lawns of mutant *E. coli* K-12 strains lacking functional receptors (*ΔlamBΔompC*, *ΔompFΔompC*, or *ΔlamBΔompF*) (**Fig. 1, Figs. S4-S8**). At the end of the experiment, we repeated this procedure by spotting simultaneously from samples from each day from all populations (stored at 4°C). For each population in which plaques were observed on the *ΔlamBΔompC* host, we defined the switching day as the first day we observed plaques in either the daily spotting during the experiment or this end-of-experiment spotting. Note that in Lines 5 and 8 cases we observed rare plaquing in daily spotting during the experiment but not in the end-of-experiment spotting, so the plaques are not visible in **Figs. S6-S7**.

#### DNA extraction

Each day, the remaining culture from each population was centrifuged at 10,000 g for 10 minutes in a 15 ml Falcon tube. The supernatant (lysate) was carefully transferred into a new 15 ml Falcon tube, and 0.1% chloroform was added. This mixture was then stored at 4°C. The pellet from each culture was kept in the same Falcon tube at -20°C. A volume of 2 ml from the lysate was used for DNA isolation with the Norgen Bioteck Phage DNA Isolation Spin Kit (SKU: 46800). DNA isolation from the pellet was performed using the QIAamp 96 DNA QIAcube HT Kit (Cat No: 51331). This extracted DNA was used for both barcode sequencing and whole genome sequencing.

At the end of the 30-day experiment, we also extracted lysate DNA for long-read nanopore sequencing from day 30 for all 17 populations for long-read sequencing by boiling 100 µL of lysate for 5 minutes at 98°C. For Line 9, the day 30 sample yielded low read depth due to low phage abundance, so we instead used a day 27 sample. We also used this extraction protocol on a lysate sample and a plaque sample from the pooled-line experiment in order to detect recombination events (see “Rare recombination events restore an ancestral phenotype” below).

#### Whole genome sequencing and data analysis

We sent DNA from pellet samples at seven timepoints (Days 3, 6, 11, 15, 20, 26, 29) for six focal populations for library preparation and sequencing. Short-read sequencing was performed by

SeqCoast Genomics (Portsmouth, NH, USA) using the Illumina DNA Prep tagmentation kit on an Illumina NextSeq 2000 (2 × 150 bp; 200 Mbp / 1.3 million reads per sample). For three populations (Lines 9, 11, 12), sequencing failed for the day 20 sample due to insufficient reads. Long-read Oxford Nanopore sequencing was performed by SeqCoast Genomics for phage library time zero samples (300 Mbp per sample) and by Angstrom Innovation (Berkeley, CA, USA) for lysate and plaque samples from the end of the experiment.

#### Ancestral references

We sequenced the complete genome of λ*cI26* both prior to and following barcoding in order to establish a reference point for genetic comparisons with the evolved phage. We first used short read data from the ancestral population to assemble a genome reference. Briefly, reads were quality-trimmed with cutadapt v5.0 (*41*) within trim_galore v0.6.10 (default parameters) (*42*), and bbduk v39.06 (qtrim=r, trimq=20, maq=20), normalized to 100x coverage with bbnorm v39.06 (target=100 min=2) (*43*), and assembled with SPAdes v3.15.5 (*44*) (--isolate -k 21,33,55,77,99,121). The genome was then manually curated by adding the barcode region and by transferring annotations from the reference genome (NCBI: NC_001416.1).

To construct a reference for the *E. coli* host strain, we used biopython to add the pRH90-derived barcoded Tn7 locus to the NEB 10-beta reference (NCBI: NZ_CP053604.1) and added the LbCas12LOM plasmid as an additional contig. For all mutation calling, we combined these two sequences with the barcoded λcI26 genome to create one reference for the coevolving populations.

#### Mutation calling

We ran breseq in polymorphism mode to call mutations in each sample (*45*, *46*). To get frequency evidence across timepoints for most mutations, we ran breseq a second time for each evolution sample using the “--user-evidence-gd” option using a merged genomediff file created by gdtools merge (note that we exclude “SUB” and “DEL” mutations from this step, which can overlap with SNPs and cause errors in the second round of breseq). We further filter these data according to the following criteria:

1) Mutations are excluded if they are fixed (>95%) in any of the time zero samples
2) Mutations are excluded if they do not have at least one timepoint where the mutant allele is present at at least 10% frequency and represented in at least 3 reads on each strand
3) Mutations are excluded if they are rejected by breseq for occurring in homopolymer runs
4) Mutations are excluded if they occur in the barcodes or in regions of homology between the phage and host genomes (see below)

We also excluded host or phage mutation data samples from days 20, 26, or 29 if the barcode data from the same DNA extraction had less than 95% of reads mapping to established host or phage barcodes (see “Exclusion of samples and barcode observations” below and **Fig. S17**). Finally, we only calculated frequency for mutations with a total read coverage of at least 3 reads on each strand. In **Fig. 1** and **Figs. S4-S8**, we plot only nonsynonymous, nonsense, indel, and mobile-element-insertion mutations.

We also processed our long-read nanopore data from lysate samples at the end of the experiment by running breseq in polymorphism mode. To calculate specific amino acid change frequencies, we used sam2codfreq (https://github.com/hivdb/codfreq) to infer codon frequencies from the breseq output BAM files (**Figs. S2-3**).

##### Homologous segments and recombination

Homology between the phage and prophage genes in the host genome could lead to both (artifactual) misalignment of reads or (real) recombination between phage and host DNA. We identified regions of homology between contigs in our combined reference genome using blast (word_size: 11, evalue: 1e-3). To detect recombination from the host into the phage genome, we inspected the coverage of unique kmers in these homologous regions over time in each replicate evolution experiment. In five of six sequenced populations, coverage of the phage genome near the end of the experiment is at least ten times greater than coverage of the *E. coli* genome, so any *E. coli* kmers that represent DNA recombined into the phage genome will also have notably higher coverage. We observe this pattern in only two populations, Line 12 and Line 14, both of which also have evidence of novel breakpoints in our breseq data (**Fig. S18**). While the lack of this pattern in other populations suggests there are no other high-frequency phage lineages with homologous DNA acquired from host prophages, we cannot rule out lower-frequency events or recombination from the phage genome into host prophages, which is difficult to distinguish from misalignment artifacts. We investigated these cases in more detail using long-read sequencing, see “Rare recombination events restore an ancestral phenotype” in the Supplementary Text.

#### Barcode sequencing and data analysis

##### BarSeq of Phage and Bacterial samples

BarSeq PCR was performed as previously described (*40*, *47*). Libraries were sequenced on an Illumina HiSeq4000 instrument using single-end 50 bp reads.

We extracted barcodes from sequencing files using an established method (MultiCodes.pl, see Price et al. (*48*)), combined barcode counts from all samples together into one file, and corrected barcode errors using an established method (DeletionCorrect, see Johnson et al. (*49*)).

##### Barcode assignment

We used the four time zero samples for both the *E. coli* and phage λ libraries to determine which barcodes are from each library. We define *E. coli* barcodes as those for which the median read count in the four *E. coli* time zero samples is 1) greater than or equal to five and 2) greater than or equal to 10 times the sum of reads in the four phage time zero samples. Using these criteria, we identified 389 *E. coli* barcodes. Using the reciprocal criteria (median phage time zero count is >=5 and >=10X the sum of *E. coli* time zero reads), we identified 53,564 phage barcodes. However, because the barcoded phage library is much more diverse than the *E. coli* library, many true phage barcodes may not have a median time zero read count of 5 or more. To address this, we use one additional source of evidence that barcodes belong to the phage pool: they should have the bases "ATG" at positions 8-10. Due to errors in oligo synthesis, not all phage barcodes will have this pattern, but, for example, it holds for 99.22% of the 53,564 phage barcodes identified using time zero counts. We identify 74,562 additional phage barcodes that are not already classified as *E. coli* barcodes, have at least 10 reads across all lysate samples, and have "ATG" at positions 8-10. This brought the total number of identified phage barcodes to 128,126. Among the non-*E.-coli* barcodes with at least 10 reads across all lysate samples, 97.97% have "ATG" at positions 8-10, suggesting that these criteria effectively identify phage barcodes. In contrast, only 1.29% of the identified *E. coli* barcodes have "ATG" at positions 8-10, in accordance with the null expectation (1.56%). The remaining 43,359 unclassified barcodes are likely mostly phage barcodes (65.96% have "ATG" at positions 8-10), and all have very low read counts across our samples, totaling 0.03% of reads in lysate data and 0.02% of reads in the pellet data. We do not consider these barcodes in our analysis.

#### Exclusion of samples and barcode observations

During analysis, we noticed that some of the Day 20-28 pellet samples had high levels of cross contamination. This cross-contamination appears random and does not persist in any of the evolution experiments. It also was present only in samples processed together in two 96-well plates, suggesting it occurred during DNA extraction or library preparation. To minimize the effects of these artifacts, we excluded some barcode count observations and some samples. To exclude barcode count observations, we took advantage of the fact that by the second and third week of the experiment, barcode diversity has collapsed in all of the evolution experiments, and only a small number of largely unique barcodes are established. We called a host barcode "established" if it has a median frequency (as a fraction of all reads in the sample) on Days 7-14 (inclusive) was at least $10^{-4}$ in the pellet data. We called a phage barcode “established” using the same criteria, but with the lysate data. We then excluded barcode count observations for non-established barcodes from Day 18 until the end of the experiment across both pellet and lysate samples. Even after these exclusions, some replicates clearly had deviations in barcode frequencies confined to single timepoints indicative of DNA and library prep cross contamination. We inspected the log frequency trajectories of each replicate and excluded an additional 32 samples (~5% of the 600 sequenced pellet samples) from analysis (**Fig. S17**). We also excluded any sample with fewer than 100,000 reads.

#### Identifying sweeps in phage and host coevolution populations

For each one-day interval, we measured the log-fold change in frequency of each barcode for all barcodes with more than 10 reads in the second timepoint of the interval. In traditional single-species lineage tracking projects, log-fold change values would be converted to lineage fitness by subtracting the log-fold change of some putatively ancestral class of barcodes and dividing by the number of generations elapsed in a day (*15*). Our experiment has several important differences from these studies:

1) The number of barcoded host lineages is much lower in our experiment, and the per-barcode cell population at the bottleneck is much higher.
2) The number of generations elapsed in a day is not determined only by the daily dilution; phage-mediated cell death and varying population sizes make this value hard to define.
3) Selection pressures are extremely strong on the first few days of the experiment.

For these reasons, we report log-fold changes relative to the median barcode log-fold change in the population instead of explicit fitness values. We only use barcodes with more than 10 reads in both timepoints and require that at least 500 barcodes (for phage samples) or 200 barcodes (for *E. coli* samples) match these criteria to use this reference. On day one of the experiment, we assume that most host and phage barcodes are composed of almost entirely ancestral cells, so the median barcode likely represents ancestral fitness. By days 2-3, however, we see signatures of sweeps in both host and phage coevolution populations. In phage, these sweeps are evident from the dramatic rise in a few barcoded lineages and the crash of most lineages (**Fig. 2D**).

In the hosts, we don’t see this same crash in barcode diversity, but we have strong evidence that beneficial mutations are spreading through the population. The median barcode log-fold change *increases* on day 3, such that the median barcode has a fitness similar to lineages that had the highest fitness on day 1 (**Fig. S9A**). This pattern also makes sense in the light of what we know about the system. DH10B has elevated IS element activity. Durfee et al. (*50*) measured the rate of IS-mediated insertions in the *cycA* gene at approximately $10^{-6}$ per generation, and the known targets of *lamB* and *malT* combined are 2.86 times longer than *cycA*, so we expect the rate of resistance mutation to be at least $2.86 \times 10^{-6}$ per generation. Each host barcode is represented by approximately $2.5 \times 10^5$ cells at the bottleneck (assuming $10^9$ cells/mL in LB), yielding an effective population size of $1.15 \times 10^6$ (*51*). This means that *malT* or *lamB* IS insertion mutations were likely to have occurred in most barcoded populations in the first days of the experiment or during library outgrowth before the experiment. We can use barcoded lineages with pre-existing mutations, which behave similarly across replicates, to estimate the fitness effects of these mutations. The barcode TATAGAAGGTCTAGCTAAGT, which is associated with an IS insertion in lamB (see “Calling putative barcode-mutations associations” below), has a log-fold change 2.75-4 units above the median barcode on day 1. Because this barcoded lineage is likely to be composed of both ancestral and mutant cells on the first day, these values probably underestimate the fitness advantage of this mutation, but we conservatively estimate $s$ as 4 / $g$, where $g$, the number of generations, is $\log_2(100) = 6.64$, so $s \approx 0.6$.

In a simple Wright-Fisher simulation with 6 generations per day, $s = 4/6$, the expected mutation rate ($2.86 \times 10^{-6}$ per cell per generation), and the population size of a single barcoded lineage ($2.5 \times 10^5$ at the bottleneck), the results fit well with our hypothesis. The simulation predicts that lineages should consistently have a mutation sweeping within them on day 3, and if we simulate 1-2 days of growth with $s=0$ before phage are added to the population (representing library outgrowth steps) the sweep is nearly complete by day 3 (**Fig. S9D**).

Because of this rapid adaptation, we quickly lose the ability to measure the fitness of lineages against an ancestral reference. Instead, we focus in the rest of our analysis on the log-fold change of barcoded lineages (centered on the median log-fold change among lineages), which is linearly related to fitness.

#### Identifying lineages with significantly different fitness than the median barcode

As shown above, sweeps occur quickly in this experiment. However, on day 1, the median barcode behavior is likely representative of ancestral fitness, and on subsequent days in the coevolving host populations, the median barcode represents the median behavior of a lineage with a first beneficial mutation.

In order to determine whether barcoded lineages differ in fitness from the median barcode fitness, we calculated the likelihood of our data using the noise model from Levy et al. (*15*) and compared two hypotheses: that the true fitness of a barcoded lineage is our measured value or that it is 1 (ancestral). Measuring the noise parameter kappa is difficult for this data because the host data does not have a large number of barcoded lineages, and in the phage experiment, the neutral lineages go extinct very quickly. For this reason, we chose a relatively high and therefore conservative value of kappa, 5.

The likelihood given some expected number of reads $r_{exp}$ is:

$$P(r_{t+T}|r_t) \approx \sqrt{\frac{(r_{exp})^{1/2}}{4\pi\kappa r_{obs}^{3/2}}} \exp\left[-\frac{\left(\sqrt{r_{obs}} - \sqrt{r_{exp}}\right)^2}{\kappa}\right]$$

The log-likelihood is then:

$$\ell \approx \ln\left(\sqrt{\frac{1}{4\pi\kappa r_{obs}^{3/2}}}\right) + \ln\left(r_{exp}^{1/4}\right) - \frac{\left(\sqrt{r_{obs}} - \sqrt{r_{exp}}\right)^2}{\kappa}$$

We have two values of $r_{exp}$ to test against each other, $r_{sel}$ and $r_{neut}$, and $r_{sel} = r_{obs.}$

We can ignore the first term in the log-likelihood as a constant, and for the selection model, the number of reads is exactly the same as the observed reads, so the second term is zero. This leaves as the difference between the two likelihoods:

$$LL(sel) - LL(neut) = \frac{1}{4}\left(\ln(r_{obs}) - \ln(r_{neut})\right) + \frac{\left(\sqrt{r_{obs}} - \sqrt{r_{neut}}\right)^2}{\kappa}$$

We identify lineages whose fitness is different from the median barcode fitness during a time interval if this log-likelihood ratio is greater than 3.32.

#### Calculating daily population summary statistics

In order to understand the dynamics of coevolution, we calculated the following summary statistics:

1) **Total phage barcode frequency in pellet.** This is simply the fraction of barcode counts in a pellet sample that belong to phage, and we use this metric as a proxy for phage abundance.

2) **Total frequency of adaptive phage lineages.** A barcode is identified as beneficial on any interval (t1, t2) in the first week in which its log-fold change in frequency is greater than 0.1 above the median barcode log-fold change and its log likelihood ratio is greater than 3.32. On each day, the total frequency of adaptive phage lineages is the total frequency of barcodes that were identified as beneficial on that day or a previous day.

3) **Frequency of more susceptible host lineages.** Relative susceptibility is defined as the difference between a barcoded lineage’s log lysis ratios and a focal barcoded lineage, which has a pre-existing lamB IS insertion mutation and is maintained through the majority of the experiment in all lines. If a lineage has a median relative susceptibility of more than 1 on days 5-10 (inclusive), we consider it a “more susceptible” lineage. We then sum the frequencies of more susceptible lineages on each day. This is an imperfect measure because the focal barcoded lineage is almost certainly acquiring secondary mutations, but we believe it is our best way to estimate the fraction of the population that is more susceptible than a haplotype with lamB knocked out.

4) **Effective diversity (inverse Simpson index).** We calculated effective diversity separately for phage and host populations, with $p_i$ representing a barcode's fraction of all host reads in that sample:

$$D = \frac{1}{\sum_i p_i^2}$$

5) **Variance in the log lysis ratio among barcodes (inverse-variance weighted).** For barcodes with at least 30 reads in the pellet and lysate data, we calculated weights based on Poisson-approximate noise:

$$w_i = \left(\frac{1}{n_{\text{pellet},i}} + \frac{1}{n_{\text{lysate},i}}\right)^{-1}$$

And then calculated the weighted variance as:

$$\text{Var}_w(x) = \frac{\sum_i w_i \, (x_i - \bar{x}_w)^2}{\sum_i w_i}$$

6) **Variance in log-fold change among barcodes (inverse-variance weighted).** For barcodes with at least 30 reads in the pellet data on day $d$ and day $d+1$, we calculated again calculated weights based on Poisson-approximate noise:

$$w_i = \left(\frac{1}{n_{d,i}} + \frac{1}{n_{d+1,i}}\right)^{-1}$$

And then calculated the weighted variance as above in 5.

7) **Median change in log-fold change among barcodes.** For barcodes with at least 30 reads in the pellet data on day $d$, $d+1$, and $d-1$, we calculated the change in log-fold change between the ($d-1$, $d$) value and the ($d$, $d+1$) value. For timepoints where the $d-1$ sample is missing, we use $d-2$ (or $d-3$ if $d-2$ is also missing) to compute the per-day previous log-fold change. Then we take the median of these change-in-log-fold-change values.

For the last three statistics, we only compute them if at least 5 barcodes meet the read count criteria. **Fig. S15** shows the same panels as **Fig. 4A-D** alongside representative data for the three non-switching populations, with their data centered on the mean OmpF-switching day among the switching populations (we do not observe similar signatures in the non-switching populations).

#### Calling putative barcode-mutations associations

To make putative associations between barcodes and mutations, we first filtered our set of unique mutations to those reaching greater than 10% in at least one timepoint, and our set of barcodes in each population to those reaching greater than 5% in at least one of the timepoints for which we have whole-population sequencing data. Then for each barcode-mutation pair, we calculate its 1:1 coefficient of determination as:

$$R_{1:1}^2 = 1 - \frac{\sum (b_i - m_i)^2}{\sum (m_i - \overline{m})^2}$$

Where $m_i$ is the frequency of the mutation at timepoint i, and $b_i$ if the frequency of the barcode at timepoint i. We calculated this value for each population where the mutation occurs. Because multiple mutations commonly hitchhike together in host populations, we limited our analysis of host mutations to those in the known targets of adaptation *malT* and *lamB*. We called putative barcode-mutation associations in each population by using this method and filtering for $R^2_{1:1}>0.5$. **Figures S10** and **S19** show these associations for hosts and phage, respectively. Barcode GACCATATTAGTGAGTTATT, which is shown oscillating in Line 9 in **Fig. 3**, was associated with an in-frame 18 bp deletions in lamB in 4/6 populations, not including Line 9, but when we directly inspected the BAM file alignment data for Line 9 on day 3, we observed reads supporting the deletion. Given this observation, along with the fact that this mutation was putatively associated with the deletion mutation in most of the other lines, we manually added this putative association to our final list.

#### Plasmid integration during barcoding

Our cloning design was set up to integrate a small section of DNA from a plasmid into the phage λ genome in place of the CRISPR cut sites. When we did long-read sequencing on our phage populations, however, we noticed cases where the entire plasmid integrated into the phage λ genome. We analyzed long-read sequencing of the ancestral phage population to quantify this phenomenon. We used two approaches to quantify the rate of plasmid-integrated phage. First, we used minimap2 to align our long-reads to three separate 1220 bp sequences spanning the barcoding region: pre-barcoding, expected-construct, and plasmid-integrated. We defined a good alignment as one with more than 1150 matching bases (mlen), and where the length of the aligned query sequence was less than 1300 bp (this criterium is necessary because very long reads on a plasmid-integrated genome contain the expected-construct sequence, just spread out). No reads met the criteria for the pre-barcoding sequence, 6142 met the criteria for the expected sequence, and 3169 met the criteria for the plasmid-integrated sequence, suggesting that ~34% of phage contain an integrated plasmid. Second, we used kmers from the regions upstream and downstream of the barcoding site to determine the size of the barcode locus. We observed the expected size in 62.5% of usable reads, the plasmid-integrated size for 32.6% of usable reads, a shortened region (usually due to a deletion in the region) in 3.4% of usable reads, and a slightly larger region in which just the barcode locus was duplicated in 1.5% of usable reads. In the case of a plasmid-integration, the two barcodes were the same in 95.2% of cases, while the 19 reads with a duplicated barcode locus all had two distinct barcodes.

All of these phages have the barcode locus, and more than 95% have only one unique barcode, so we did not detect this issue when originally screening plaques and sequencing barcodes from the ancestral library. We note that this kind of structural diversity may be common in other barcode-based libraries assembled by recombination in-vivo, so preliminary long-read sequencing should be standard practice going forward. That said, we have not found evidence that this diversity in our initial pool has a large effect on our results. In order to quantify the impact of the plasmid insertion in the genome, we used the long-read data to identify barcodes associated with phage with and without the insertion and compared their dynamics. Phage with the insertion start at similar frequencies as those with the expected construct (median time zero read counts, phage-integrated: 265, expected-construct: 201; **Fig. S20A**). Surprisingly, the plasmid insertion seems to confer a fitness benefit (per-day $s \approx 0.2$) to the phage on the first day of the experiment, but this benefit is not detectable by the second day when adaptation is proceeding through mutations with fitness effects that are an order of magnitude greater (**Fig. S20B-C**). In order to track the relative frequency of plasmid-integrated phage during evolution, we compared the prevalence of kmers in the unique section of the plasmid to the prevalence of kmers in the phage λ genome using our whole-population whole-genome sequencing data. Plasmid-integrated phage go extinct in five of six populations by day 20, and in Line 14, where a plasmid-integrated lineage rose to fixation, the plasmid-integration sharply decreases late in the experiment, suggesting that the region was looped out by recombination in the lineage dominating the population by the end of the experiment (**Fig. S20D**). In conclusion, while this aberrant cloning product did have an effect on the phage, this effect appears small in comparison to those quickly accumulating during adaptation, so we don't expect that any of the dynamics we observe are strongly affected by this issue. Another consideration is whether our fitness measurements (Fig. 2) could be wrong if we are measuring based on the frequency of a lineage with a plasmid-integrated and two copies of the same barcode. We can show explicitly through simple simulations that this effect is usually negligible, except in the few cases where both the frequency and fitness effect of the lineage are large (**Fig. S20E-F**).

During preliminary analysis, we noticed that two dominant barcodes in Line 16 had strikingly similar frequency dynamics. We inspected the whole genome sequencing reads containing the barcode locus for Line 16 samples and found that these barcodes are part of the same duplicated barcode locus. We combined these barcodes in our final dataset, using the mean reads at each timepoint. We did not observe any other high frequency barcodes with a similar pattern; the other populations are dominated by single barcodes or a few barcodes with very different frequency trajectories. Since these duplicated barcode loci make up ~1.5% of time zero phage, they are unlikely to have any other major effect on our results, though we note that some small fraction of low frequency barcodes likely belong to pairs that represent the same lineage.

We also looked for aberrant barcode loci in *E. coli* by looking at the distance between kmers on either side of the barcode locus and either side of the Tn7 insertion site in our whole-population whole-genome sequencing data and did not detect any issues.

### Supplementary Text

#### Nucleotide-level parallelism during phage adaptation and the genetic determinants of OmpF binding

Mutations appeared throughout the genome (**Fig. S2**), but gene J showed the strongest positional concentration. In J, mutations were nonsynonymous and repeatedly fixed at the same codons across independent populations (**Fig. S3**). We identified 36 unique amino acid substitutions at a frequency of at least 5% across 24 codons, with 32 clustered within residues 960 to 1132 in the C-terminal host-specificity region. We observed widespread parallelism across this region. Previous work established that the shift to OmpF can proceed through gene J and requires at least four mutations, including three specific nucleotide changes that alter codons S1012 and D1107 (*26*). These mutations are common in our experiment, but many of the lines that evolved to bind OmpF do not have the same specific mutations.

Codon 1107 mutated to five different residues across 15 populations, with multiple alleles commonly found in the same population. The S1012 serine identified in prior work is one of two adjacent serines, and our populations predominantly mutated the alternative residue, S1011G. These two alleles rarely co-occurred in the same genome. In Line 5, where both S1011G and S1012G segregated at intermediate frequencies, individual long reads carried either one or the other allele, suggesting that these two independent mutations are competing for the same functional outcome (though note that the two mutations are found together in some of the reads from Line 14). These data demonstrate that the canonical S1012G allele is not strictly required for OmpF use in this genetic background and suggest that there is structural flexibility in the paths to host-range expansion.

Most mutations outside gene J were unique to individual populations, except for a few recurrent cases. The holin gene S was mutated in 12 populations, with the D8G mutation represented in five of them. The tape measure protein gene H had four sites with mutations in multiple populations (F280L in six, A304V in four, A298T in four, N290D in two). The V188A mutation in the late-gene antiterminator Q was observed in two populations, and a synonymous change at T codon 141 was observed in three. We observed mutations in the intergenic regions between Q and S in 10 populations, including three host-derived IS insertions.

#### Rare recombination events restore an ancestral phenotype

Near the end of the initial 30-day evolution experiment, we observed weak plaquing on a Δ*lamB*Δ*ompF* host in Line 14, suggesting that a rare genotype in that population may have expanded its receptor breadth beyond these two receptors, likely towards binding OmpC (*17*, *21*). We tried two approaches to amplify this lineage. First, we tried to isolate the lineage by repeated amplification and plaquing of the culture on the Δ*lamB*Δ*ompF* host, which was moderately successful but only yielded unstable or weak plaquing phenotypes. Second, we performed a secondary evolution experiment in which we mixed all 17 coevolved lines together and evolved six replicate lines for another six days, following the same protocol as the original experiment (**Fig. S21**). This brought phage and hosts from every source line into direct competition for the first time, including this putative OmpC-binding lineage, OmpF specialists from the switching lines, LamB specialists from the non-switching lines, the rare variants present in each, and hosts with different resistance profiles. Within two days, OmpC-mediated infection was detectable across the pooled cultures. We isolated a stable plaque on the Δ*lamB*Δ*ompF* host and were surprised to find that it carried a barcode from Line 12, one of the three populations scored as non-switching across the original experiment.

To understand the genetic changes responsible for this host-range expansion, we used long-read sequencing data from the lysate from every population at the end of the evolution experiment, two of the mixed populations at three timepoints, and the two putative OmpC-binding plaques. In all populations with putative OmpC-binding, we uncovered events in which part of the side tail fiber (*stf*) gene and an entire copy of the tail fiber assembly (*tfa*) gene from host prophages are recombined into the $\lambda cI26$ genome (**Fig. S14**). In the ancestral temperate phage Ur-$\lambda$, *stf* and *tfa* are implicated in OmpC binding (*52*, *53*), and $\lambda cI26$ has a deletion that truncates the *stf* gene and deletes the *tfa* gene, so these recombination events represent a reversion to an ancestral state, though with diverged homologs of each gene or gene fragment.

In the lineage from Line 12, we can roughly trace the steps involved (**Fig. S14B**). First, an IS element inserted into the $\lambda$ genome near the partial *stf* gene, an event that we detect in Line 12 from day 26 onwards. Second, a prophage region homologously recombines into the $\lambda$ genome from a region of homology to the IS insertion, forming a haplotype with a complete *stf* and *tfa* genes, which we detect in Line 12 at day 30. This second step is presumably enabled by an IS insertion into this prophage, which creates a second block of homology and enables recombination; we never observed this intermediate event but suspect that it existed transiently or rarely in the Line 12 host population. Third, a region from the start of a second prophage’s *stf* gene recombines into the $\lambda$ genome, forming several unique haplotypes that we observe in the mixed populations and the putative OmpC-binding plaque from a mixed population.

In Line 14, we observe a similar recombination event between the first prophage and the $\lambda$ genome, this time involving a duplication of part of gene J (**Fig. S14C**). Our difficulty in isolating a stable OmpC-binding plaque from this haplotype may be in part due to the frequency of recombination that reverts this duplication and removes the side tail fiber region. The unstable OmpC-binding plaque we isolated from Line 14 also had recombination from the second prophage into the start of *stf*, suggesting that both of these events were necessary for this receptor-switching phenotype (Fig. S14C). Note that a similar recombination event between a host prophage gene and the $\lambda$ J gene was observed in Borin et al. (*54*).

#### Phenotypic screening of phage isolates on host knockout strains

To determine how phage adaptation changed the molecular determinants of infection, we asked whether the entire host entry pathway became functionally distinct after the receptor switch. To test this, we isolated single phage clones from three coevolution populations and one pooled population at multiple timepoints.

To isolate single phage clones, we sampled lysate by plating serial dilutions of the community culture into 5 ml of molten soft agar (LB agar with 0.6% w/v agar) infused with 100 µl of overnight cultures of the ancestral bacterial strain wild-type Keio (BW25113) and the ΔlamB Keio strain. The agar mixture was poured onto an LB agar plate, allowed to solidify, and then incubated overnight at 37°C.

We then selected two individual plaques, each originating from a single virus, from appropriate dilutions of wild-type and mutant strains. The community was only sampled on the mutant strain if it evolved to bind to OmpF or OmpC, as determined by daily spot test during the evolution experiments. Phage stocks were grown on a representative host in LB for 6 hours to minimize any further evolution and were stored with 2% chloroform at 4°C.

We screened these clones against a panel of Keio deletion strains covering the known λ entry determinants (*55*). We observed that the ancestral phage depended strictly on the maltose (mal) regulon genes required to express LamB, and the switched phage completely bypassed this upstream carbohydrate-metabolism regulation network to gain entry through alternative membrane porins (**Fig. S22**).

#### Tracking changes in barcode diversity through time

We wanted to characterize patterns of lineage diversity over time in the replicate experimental lines. Different barcodes could become common in each culture, so we set aside their identities and compared their ranked frequencies to understand how abundance was distributed among lineages.

Phage diversity, measured as the inverse Simpson index (see Methods), fell sharply during the first three days where the median phage effective diversity on Day 1 was approximately 25,356 and by Day 3, it was 1.16, close to the value expected when one barcode dominates. Median host effective diversity fell from 15.23 to 6.20 during the same period. The decline in effective diversity was much greater for phages than for hosts. At later time points, most phage populations were still dominated by one barcode. Host populations preserved a wider range of diversity, with several lineages remaining common between cultures. Much of the variation among later samples consequently reflects differences in the host distributions.

In **Fig. S23**, we show a UMAP (uniform manifold approximation and projection) derived from sorted host and phage barcode frequency vectors for each sample. Samples from different experimental lines occupy overlapping regions of the UMAP, which suggests that replicate cultures reached similar patterns of dominance, even when the barcodes involved differed. Several host lineages persist at appreciable frequencies after phage ancestry has narrowed to mostly one lineage.

While this analysis illustrates the reduction in barcode diversity over time in each population, we note that this measure of diversity is limited: we do not observe diversity within each barcode, which is likely substantial in this experiment.

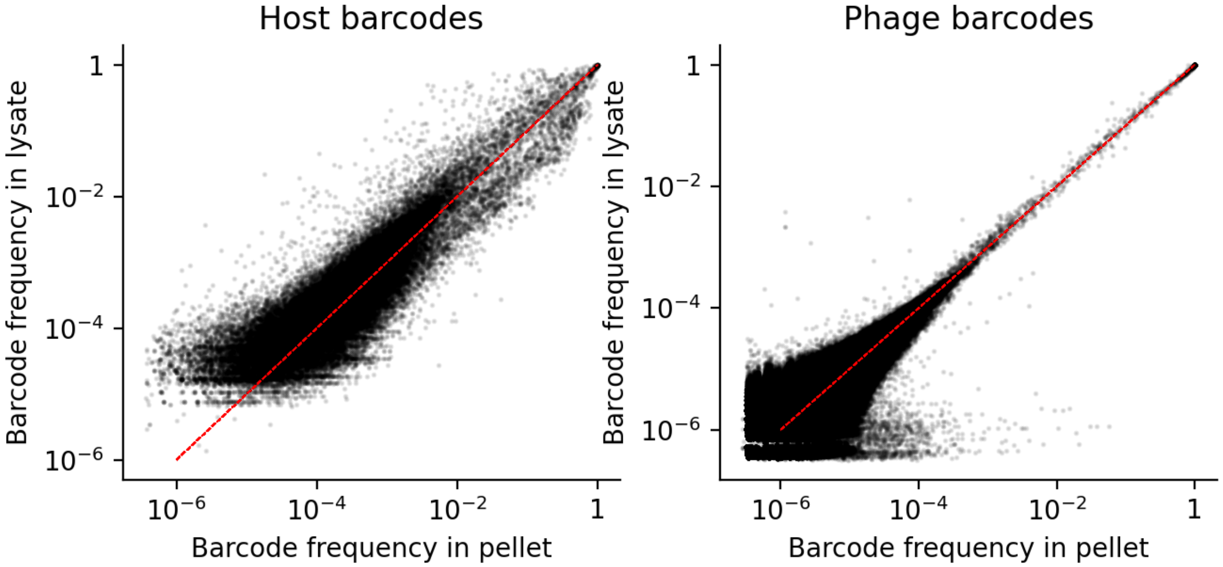


**Fig. S1. Correlations between barcode frequencies in the pellet and lysate samples for all host or phage barcodes on all days.** The outliers in the phage barcodes along the bottom of the plot are likely due to remaining issues from gDNA cross contamination (see Fig. S17).

### Supplementary Figures

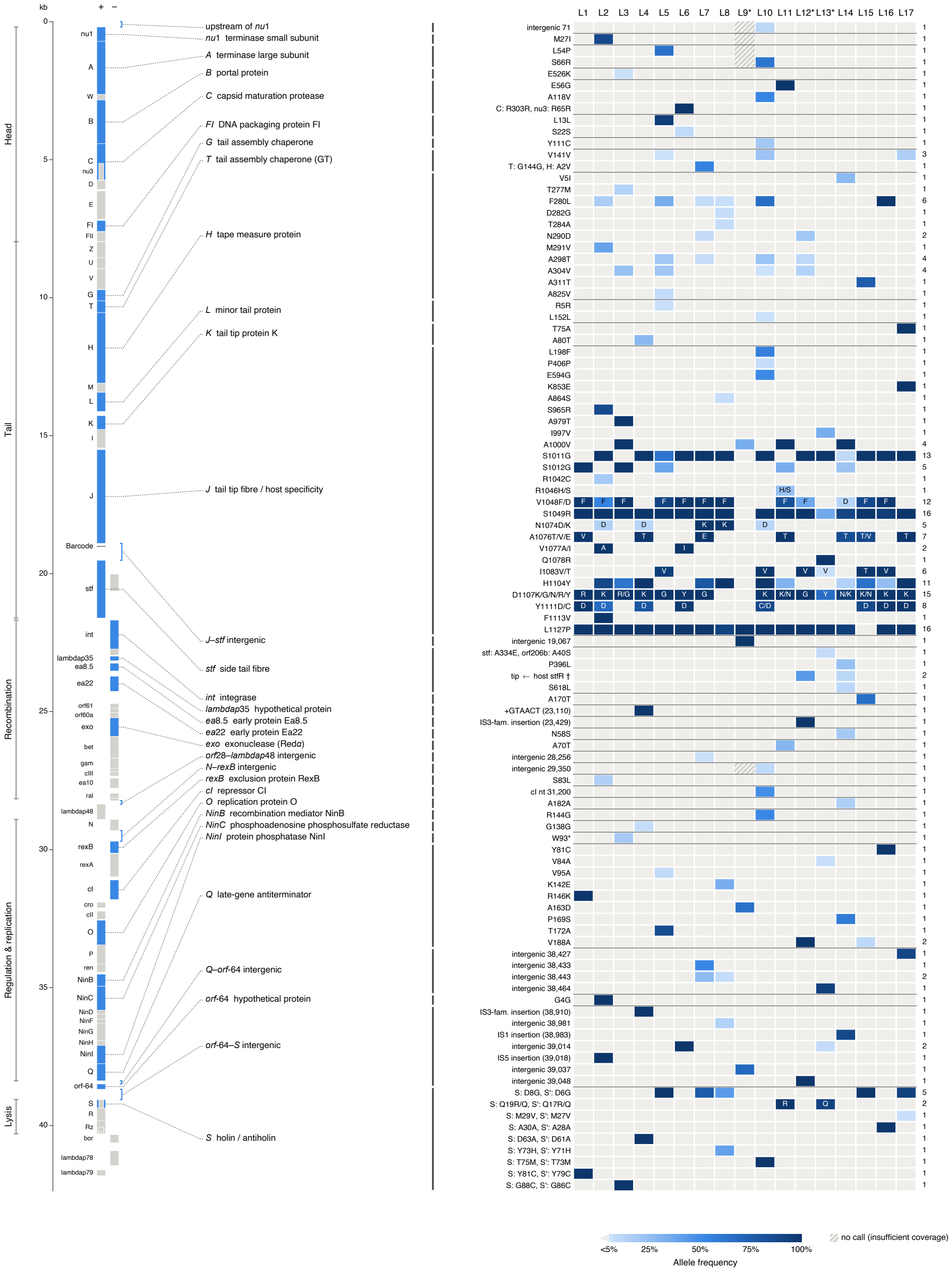


**Fig. S2. Genome-wide mutations on Day-30 λ populations.** Heatmap of every λ mutation found at ≥5% frequency in at least one of 17 independently evolved lines in 30 days. Rows are individual mutations in genome order, grouped by gene (brackets, left). Coding changes are labelled with the amino-acid change, and at loci with multiple alleles they are shown in each block. Intergenic changes and insertion-sequence (IS) insertions are labelled with their λ coordinate. Columns are the lines, and cell color is allele frequency in the population lysate (grey = not detected). Lines that did not evolve OmpF binding are marked by an asterisk. The numbers on the right count how many lines carry a mutation at each locus at ≥5%. Line 9 (Day 30) was excluded due to an insufficient read count caused by near-extinction of the phage population; instead, day 27 was used. † The 14 SNPs at λ 21,176–21,244 come from a single recombination event that replaced the *stf* tip with sequence from the host's *rac* prophage *stfR*.

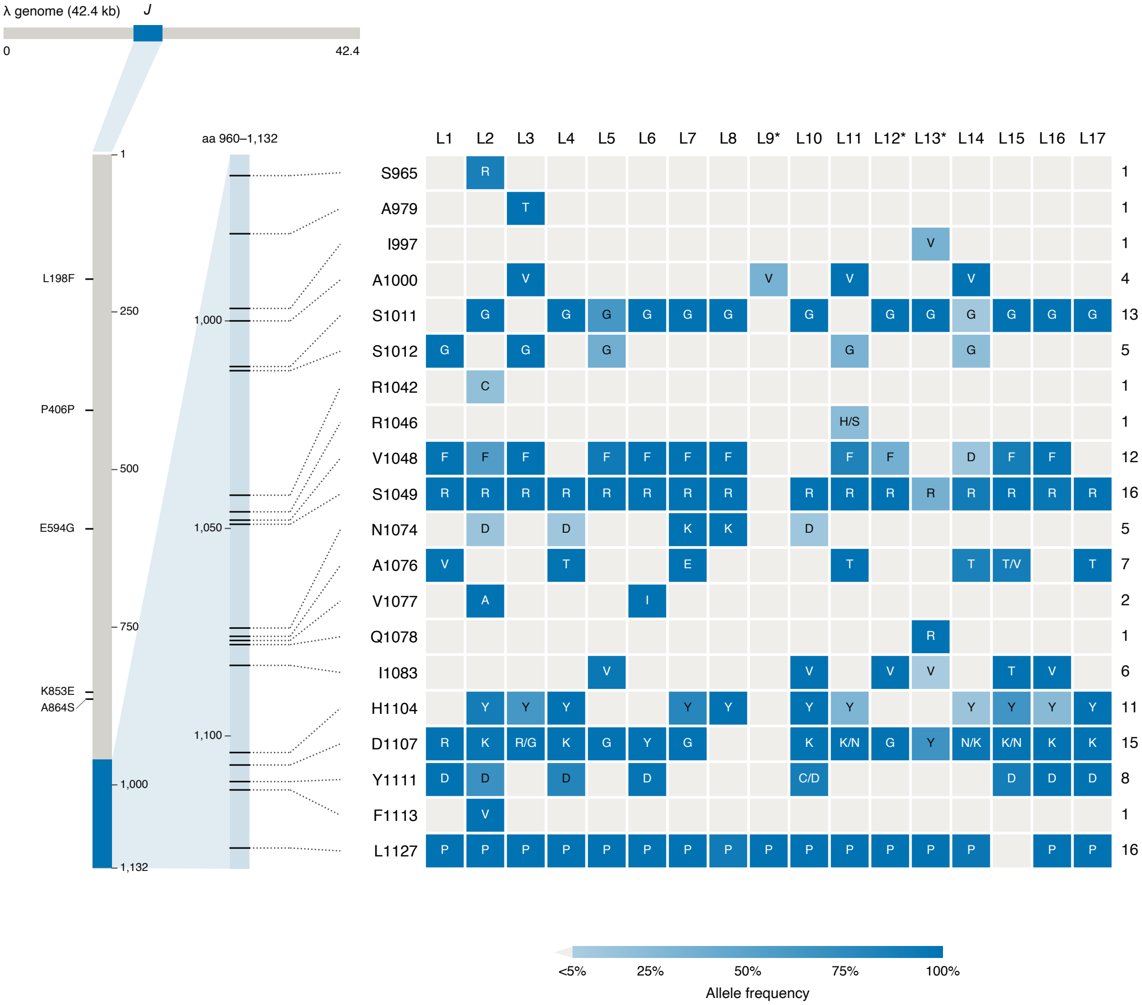


**Fig. S3. Parallel evolution at the *J* receptor-binding tip.** Every codon between J residues 997 and 1127 that changed in at least one line. Rows are codons (ancestral amino acid + position), and columns are lines. Lines that did not evolve OmpF binding are marked by an asterisk. The letter in each cell is the new amino acid; where a line has more than one allele at a codon, they are both listed. The numbers on the right count how many lines carry a mutation at each locus at ≥5%.

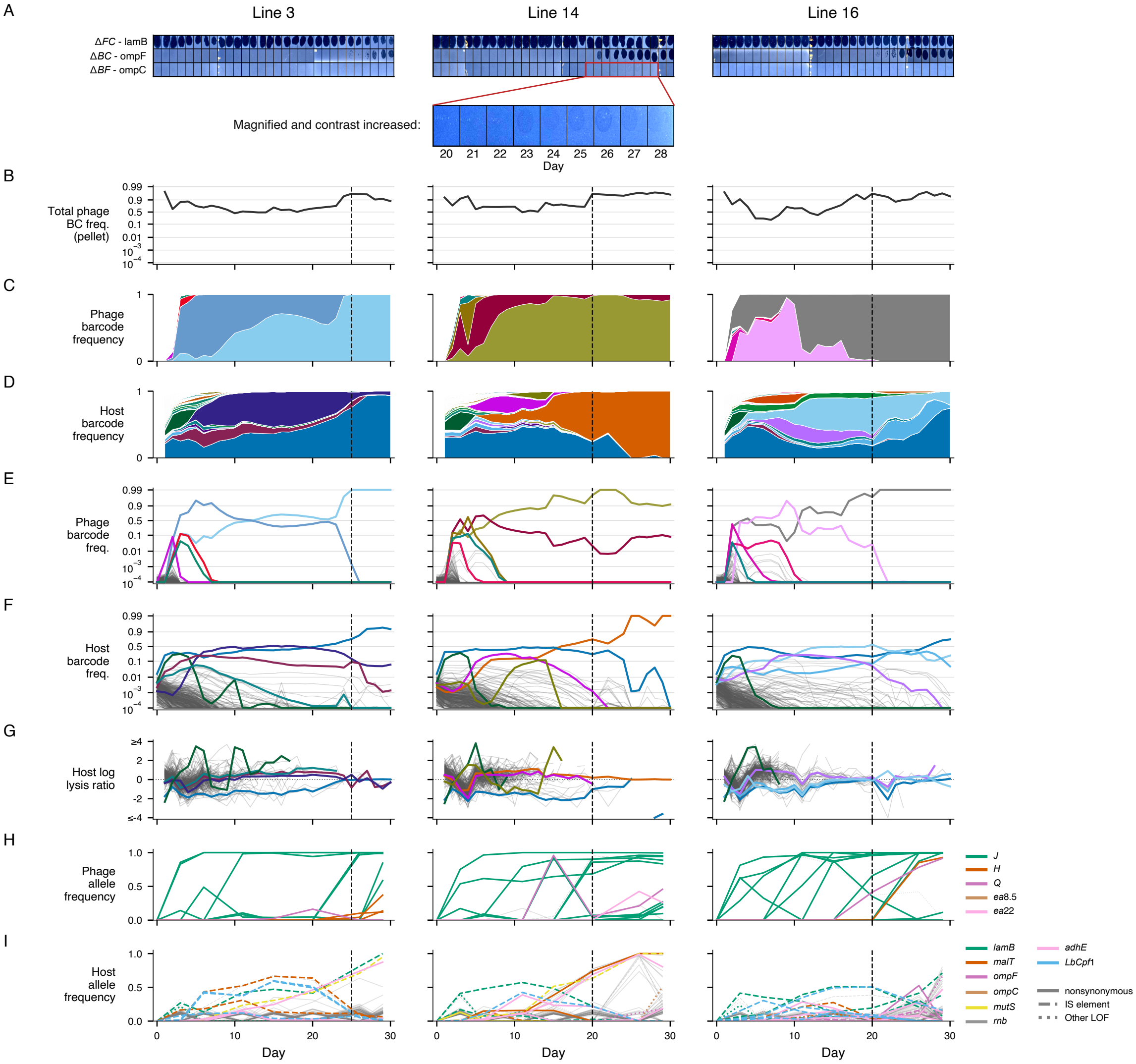


**Fig. S4. Expanded multimodal data for focal Lines 3, 14 and 16.** Note that the data here repeats Fig. 1. We present it here along with additional data for completeness and easy comparison across lines **(A)** Phage spotting assays on three hosts. **(B)** The total frequency of phage barcodes in the pellet data (a proxy for phage relative abundance). **(C-D)** Stacked frequency of barcoded phage and *E. coli* lineages, respectively. **(E-F)** Frequencies of barcoded phage and *E. coli* lineages, respectively. Note the logit scale, meant to reveal both low and high frequency dynamics. For (C-F), frequencies for phage are from using lysate barcode sequencing and frequencies for *E. coli* are from pellet barcode sequencing. **(G)** The log lysis ratio of host barcodes. **(H-I)** Mutation Frequencies identified in the phage or *E. coli* genome, respectively, from whole-population sequencing of pellet samples. Dashed vertical lines represent the day on which the OmpF-binding phenotype was first observed. The top five barcodes (by maximum frequency) are highlighted in (E-G).

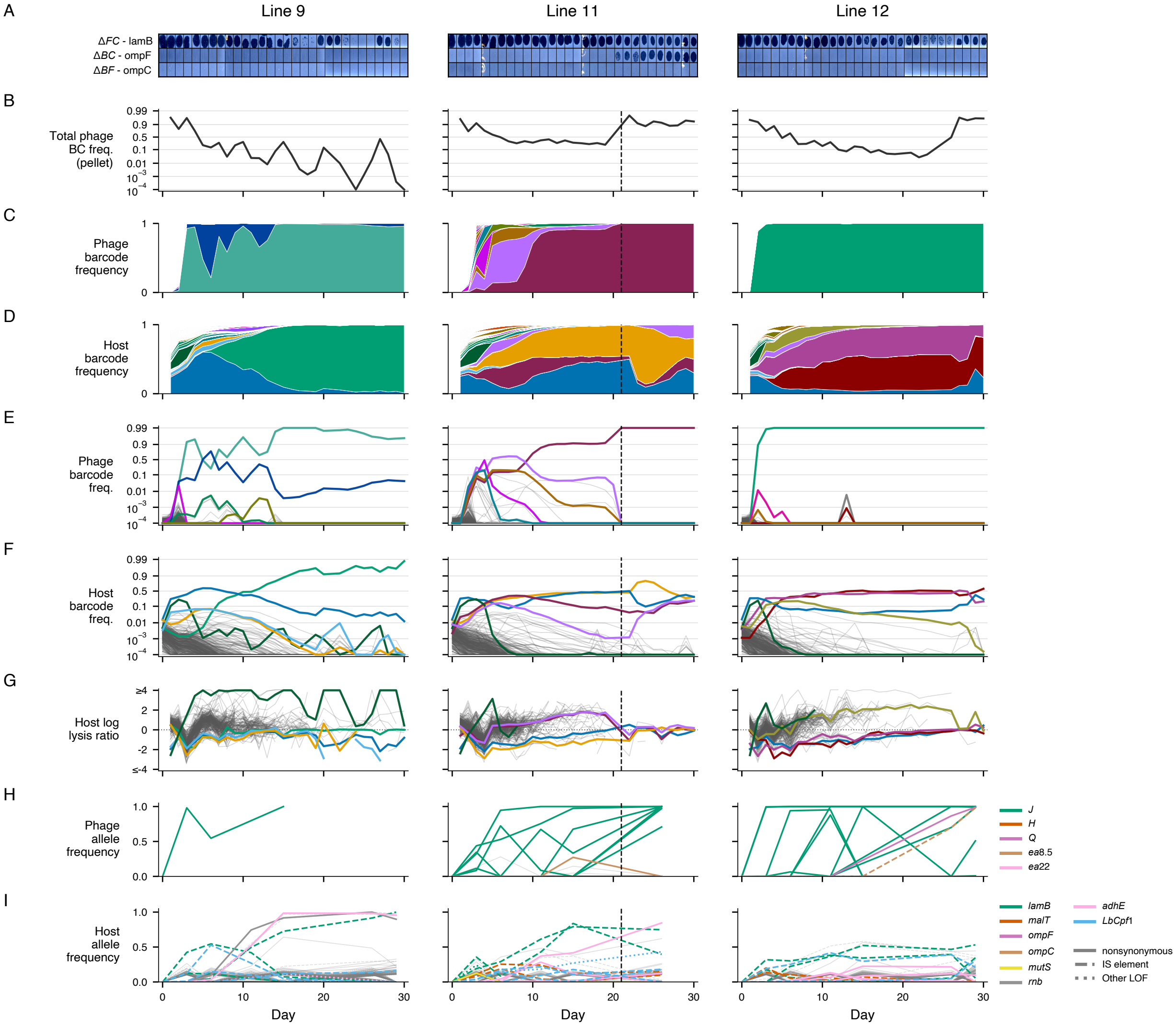


**Fig. S5. Expanded multimodal data for focal Lines 9, 11, and 12.** **(A)** Phage spotting assays on three hosts. **(B)** The total frequency of phage barcodes in the pellet data (a proxy for phage relative abundance). **(C-D)** Stacked frequency of barcoded phage and *E. coli* lineages, respectively. **(E-F)** Frequencies of barcoded phage and *E. coli* lineages, respectively. Note the logit scale, meant to reveal both low and high frequency dynamics. For (C-F), frequencies for phage are from using lysate barcode sequencing and frequencies for *E. coli* are from pellet barcode sequencing. **(G)** The log lysis ratio of host barcodes. **(H-I)** Mutation Frequencies identified in the phage or *E. coli* genome, respectively, from whole-population sequencing of pellet samples. Dashed vertical lines represent the day on which the OmpF-binding phenotype was first observed. The top five barcodes (by maximum frequency) are highlighted in (E-G).

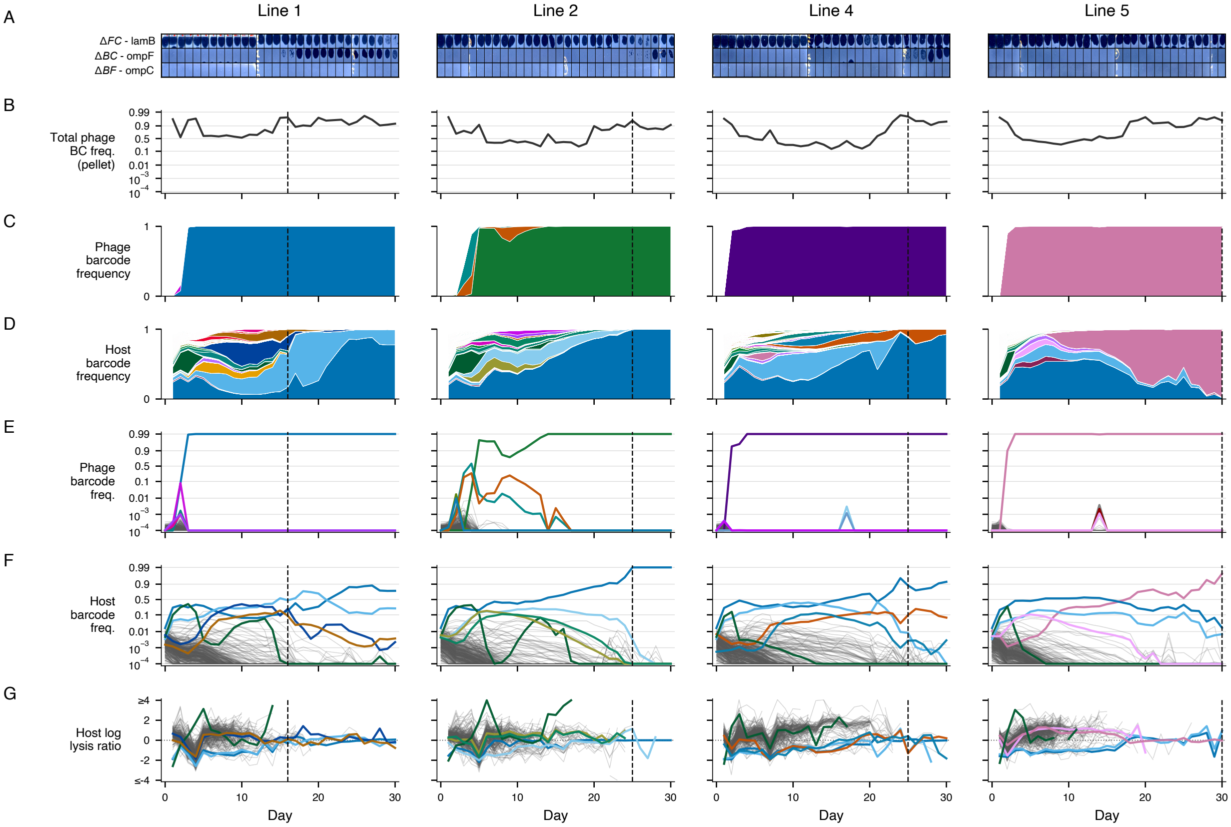


**Fig. S6. Expanded multimodal data for focal Lines 1, 2, 4, and 5.** **(A)** Phage spotting assays on three hosts. **(B)** The total frequency of phage barcodes in the pellet data (a proxy for phage relative abundance). **(C-D)** Stacked frequency of barcoded phage and *E. coli* lineages, respectively. **(E-F)** Frequencies of barcoded phage and *E. coli* lineages, respectively. Note the logit scale, meant to reveal both low and high frequency dynamics. For (C-F), frequencies for phage are from using lysate barcode sequencing and frequencies for *E. coli* are from pellet barcode sequencing. **(G)** The log lysis ratio of host barcodes. Dashed vertical lines represent the day on which the OmpF-binding phenotype was first observed. The top five barcodes (by maximum frequency) are highlighted in (E-G). Note that in Line 5, rare OmpF-binding plaques were observed in the original spotting assays, though they are not visible in this spotting assay, done after the mixed line experiment concluded.

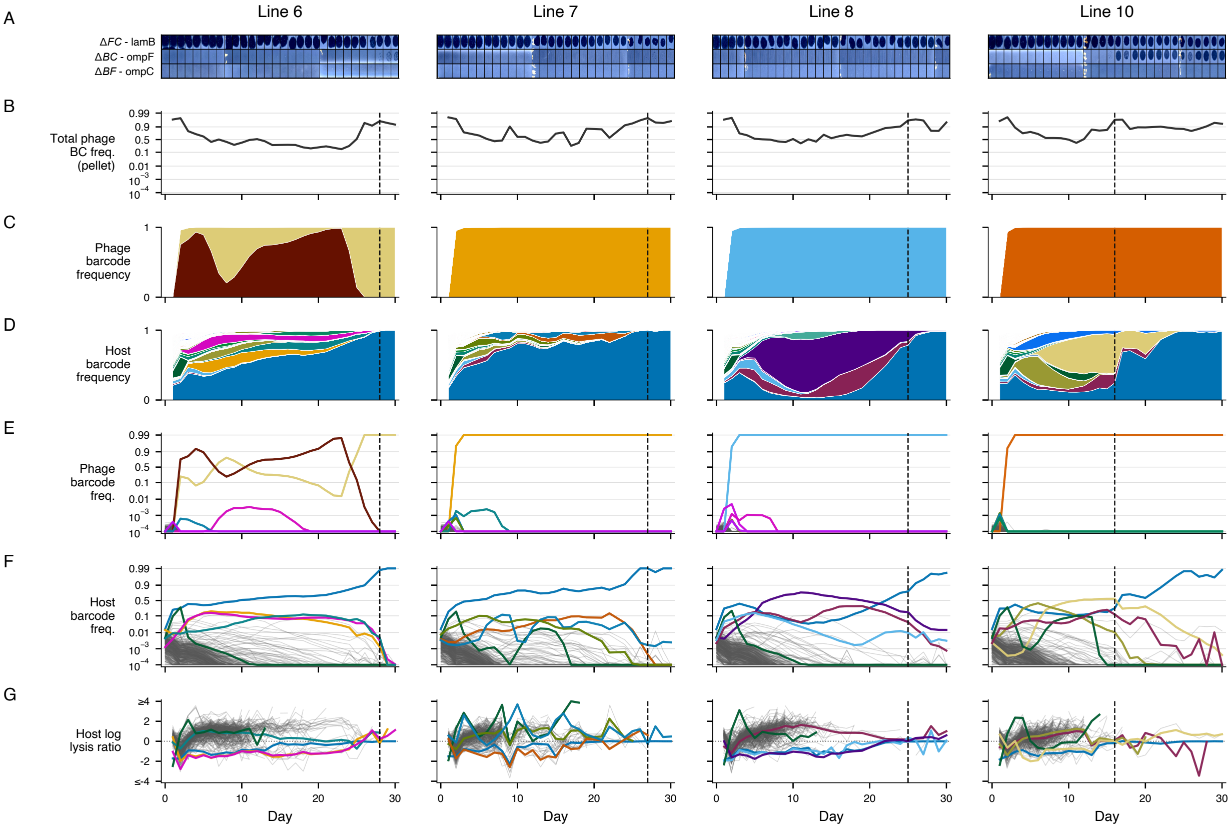


**Fig. S7. Expanded multimodal data for focal Lines 6, 7, 8, and 10.** **(A)** Phage spotting assays on three hosts. **(B)** The total frequency of phage barcodes in the pellet data (a proxy for phage relative abundance). **(C-D)** Stacked frequency of barcoded phage and *E. coli* lineages, respectively. **(E-F)** Frequencies of barcoded phage and *E. coli* lineages, respectively. Note the logit scale, meant to reveal both low and high frequency dynamics. For (C-F), frequencies for phage are from using lysate barcode sequencing and frequencies for *E. coli* are from pellet barcode sequencing. **(G)** The log lysis ratio of host barcodes. Dashed vertical lines represent the day on which the OmpF-binding phenotype was first observed. The top five barcodes (by maximum frequency) are highlighted in (E-G). Note that in Line 8, rare OmpF-binding plaques were observed in the original spotting assays, though they are not visible in this spotting assay, done after the mixed line experiment concluded.

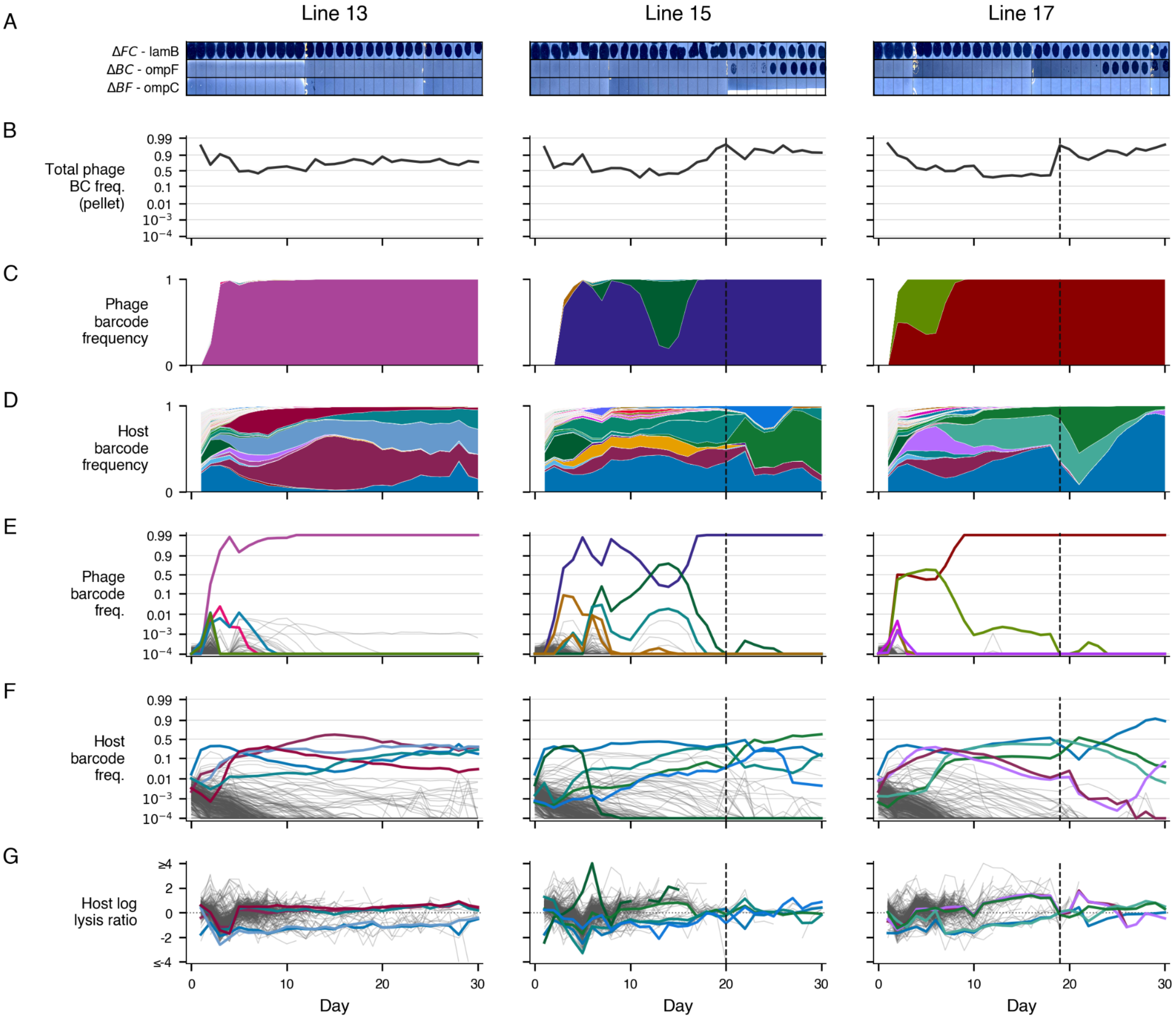


**Fig. S8. Expanded multimodal data for focal Lines 13, 15, and 17.** **(A)** Phage spotting assays on three hosts. **(B)** The total frequency of phage barcodes in the pellet data (a proxy for phage relative abundance). **(C-D)** Stacked frequency of barcoded phage and *E. coli* lineages, respectively. **(E-F)** Frequencies of barcoded phage and *E. coli* lineages, respectively. Note the logit scale, meant to reveal both low and high frequency dynamics. For (C-F), frequencies for phage are from using lysate barcode sequencing and frequencies for *E. coli* are from pellet barcode sequencing. **(G)** The log lysis ratio of host barcodes. Dashed vertical lines represent the day on which the OmpF-binding phenotype was first observed. The top five barcodes (by maximum frequency) are highlighted in (E-G).

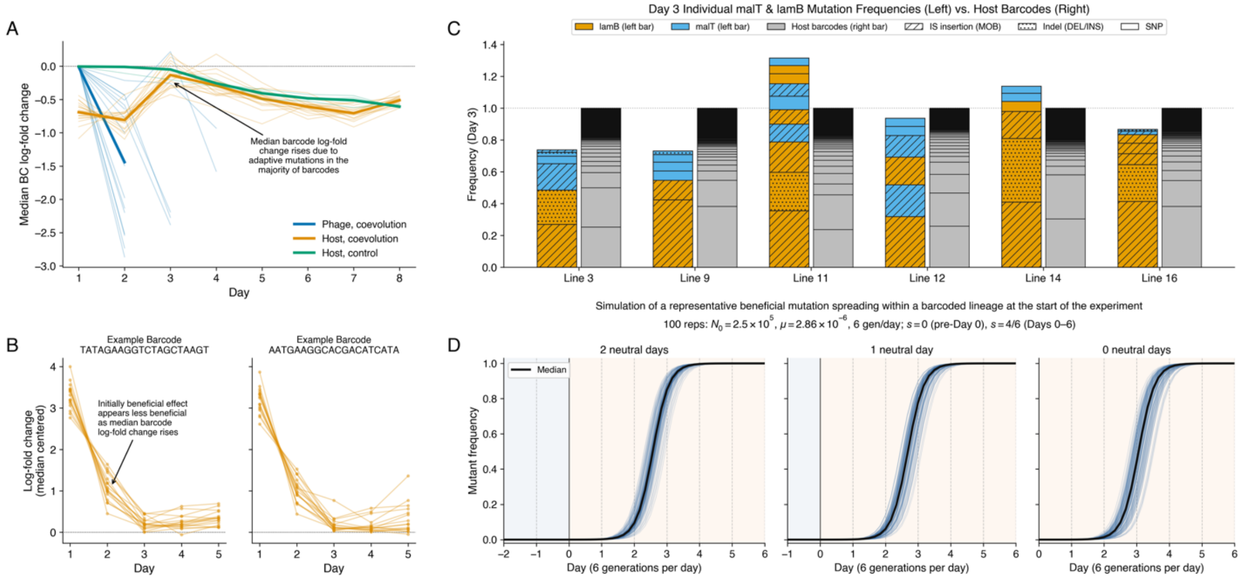


**Fig. S9. Evidence that most host lineages have a beneficial mutation by day 3.** **(A)** Median barcode log-fold change over time in the three conditions. **(B)** Log-fold change (centered by the median barcode log-fold change) for two host lineages with pre-existing beneficial mutations. **(C)** For each of the sequenced populations, the set of unique mutations called by Breseq in *lamB* and *malT* are shown at left, colored by gene and styled by mutation type. The sum of these mutations can exceed 1 because mutations can occur on the same background and because frequency estimates from Breseq are imperfect. Grey bars to the right represent the frequencies of barcodes for reference. **(D)** Simple simulations of the spread of a mutation within a barcoded lineage. The lineage has no fitness effect on the days prior to the day 0 of the experiment, then has a selection coefficient approximately equal to the mutations shown in panel (B) ($s = 4/6$) Simulations use binomial sampling and explicitly model the changing population size during daily growth and dilution.

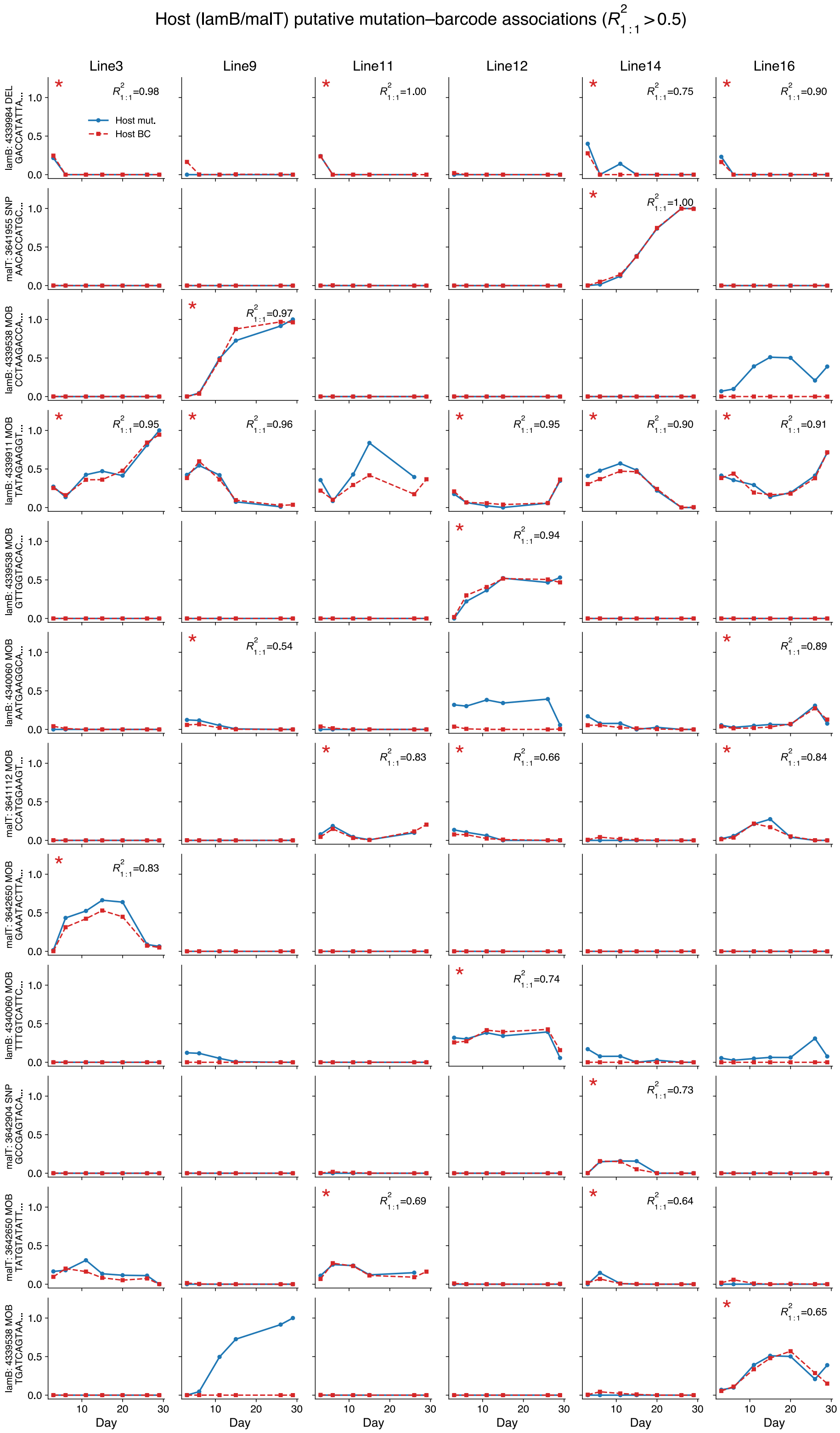


**Fig. S10. Correlations between host mutations from whole-population sequencing data (blue lines) and barcodes from barcode sequencing data (red dashed lines).** Associations that passed our thresholds for putative association are marked with red asterisks (see Methods).

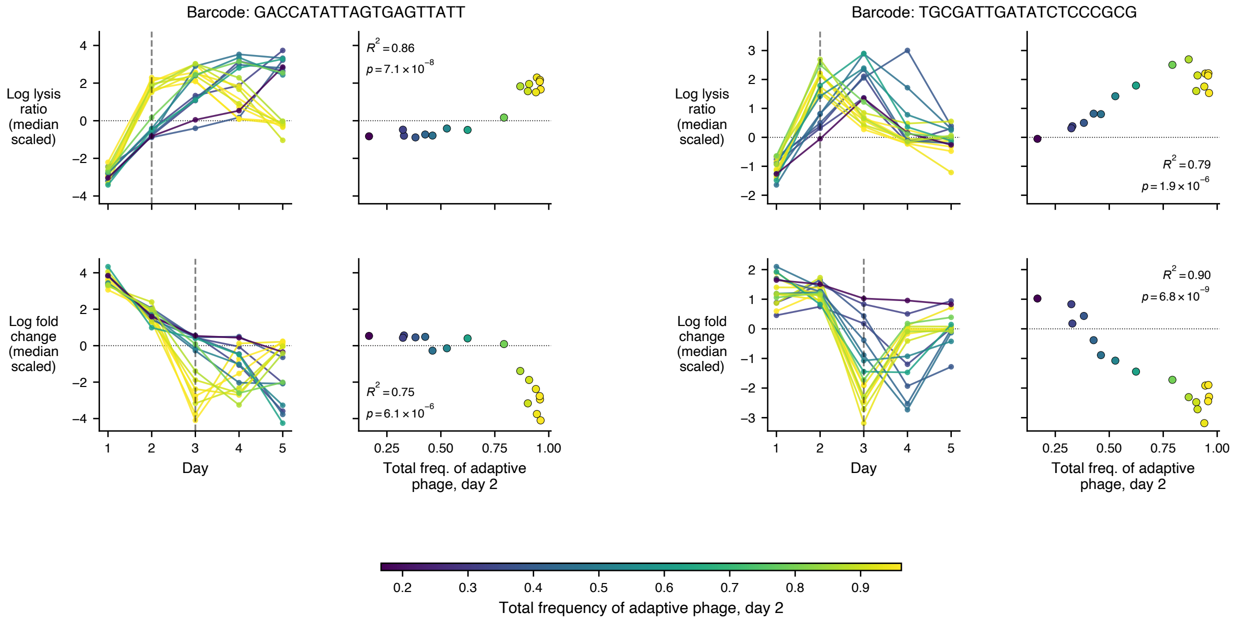


**Fig. S11. Two more example barcodes whose fitness changes in response to phage adaptations on days 2 and 3.** For each barcode, the top left plot shows its log lysis ratio over time and the top right plot shows its log lysis ratio on day 2 as a function of the total frequency of adaptive phage lineages on day 2. The bottom left plot shows its log-fold change data over time and the bottom right plot shows the log-fold change on day 3 as a function of the total frequency of adaptive phage lineages on day 2. Each line and each point represent a population, colored by the total frequency of adaptive phage lineages on day 2.

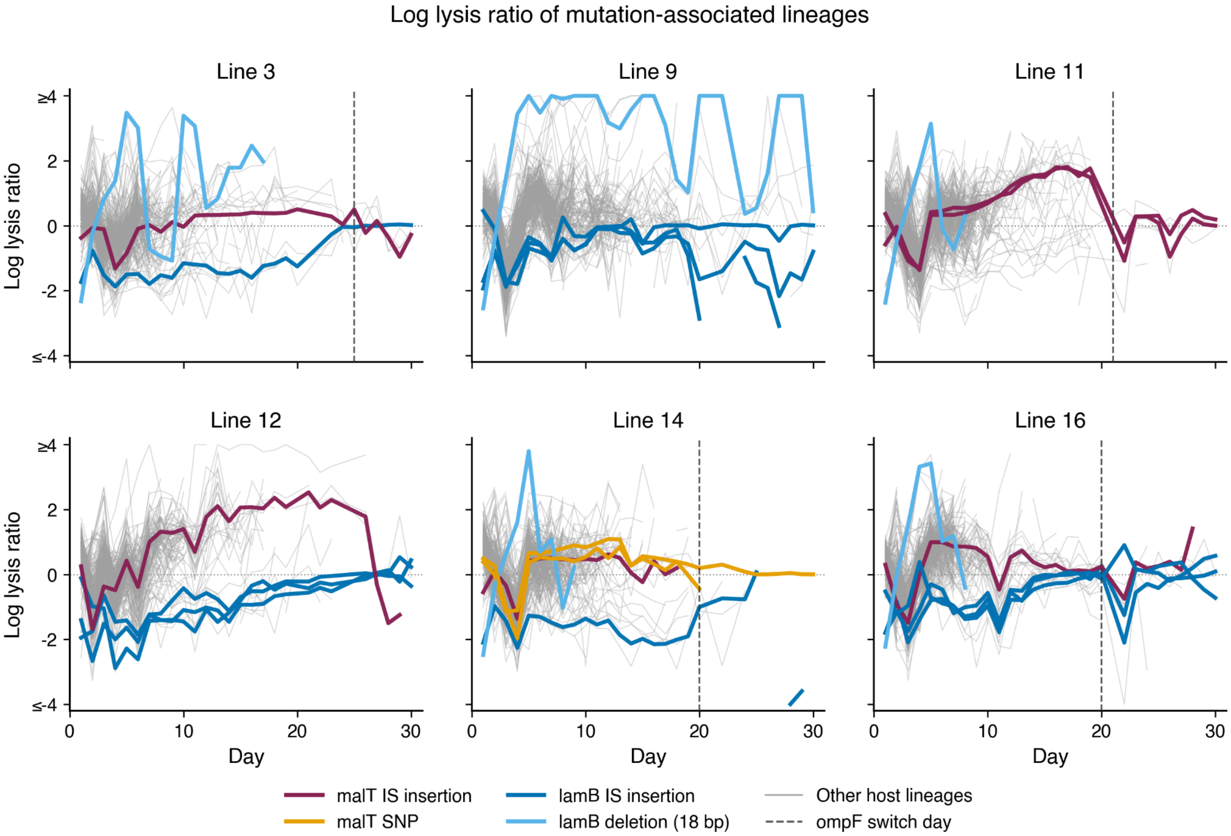


**Fig. S12. Log lysis ratios of host barcodes associated with mutations.** All other barcodes are plotted in light grey.

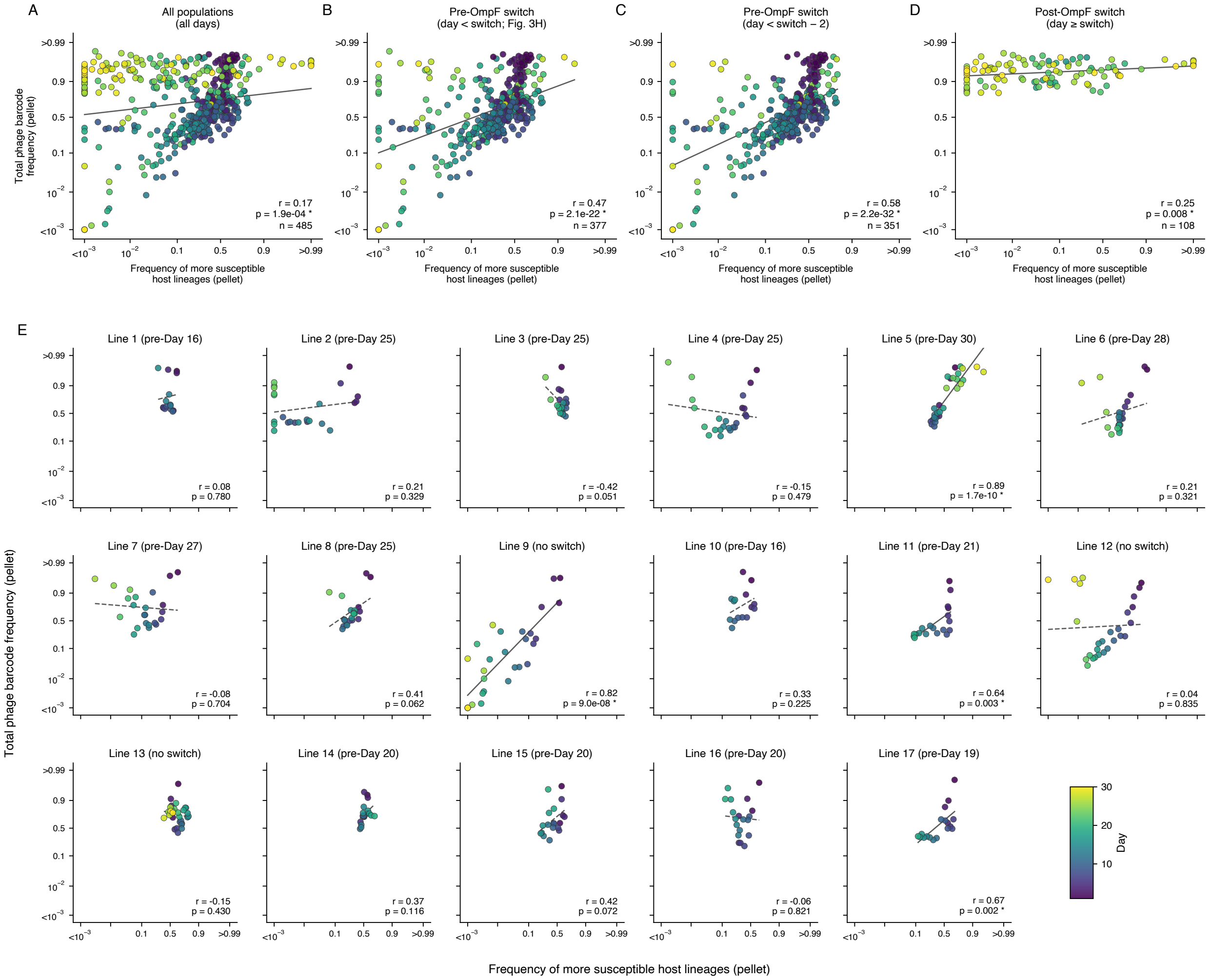



**Fig. S13. Correlations between the frequency of more susceptible host lineages and the total phage barcode frequency in the pellet, across lines.** The correlation is shown **(A)** on all days, **(B)** on days before OmpF binding was observed (same as Fig. 3H), **(C)** on days at least three days before OmpF binding was observed, and **(D)** on days after OmpF binding was observed. **(E)** The correlation for individual lines, on days before OmpF binding was observed. Points are colored by day, and linear regression (OLS) results are shown.

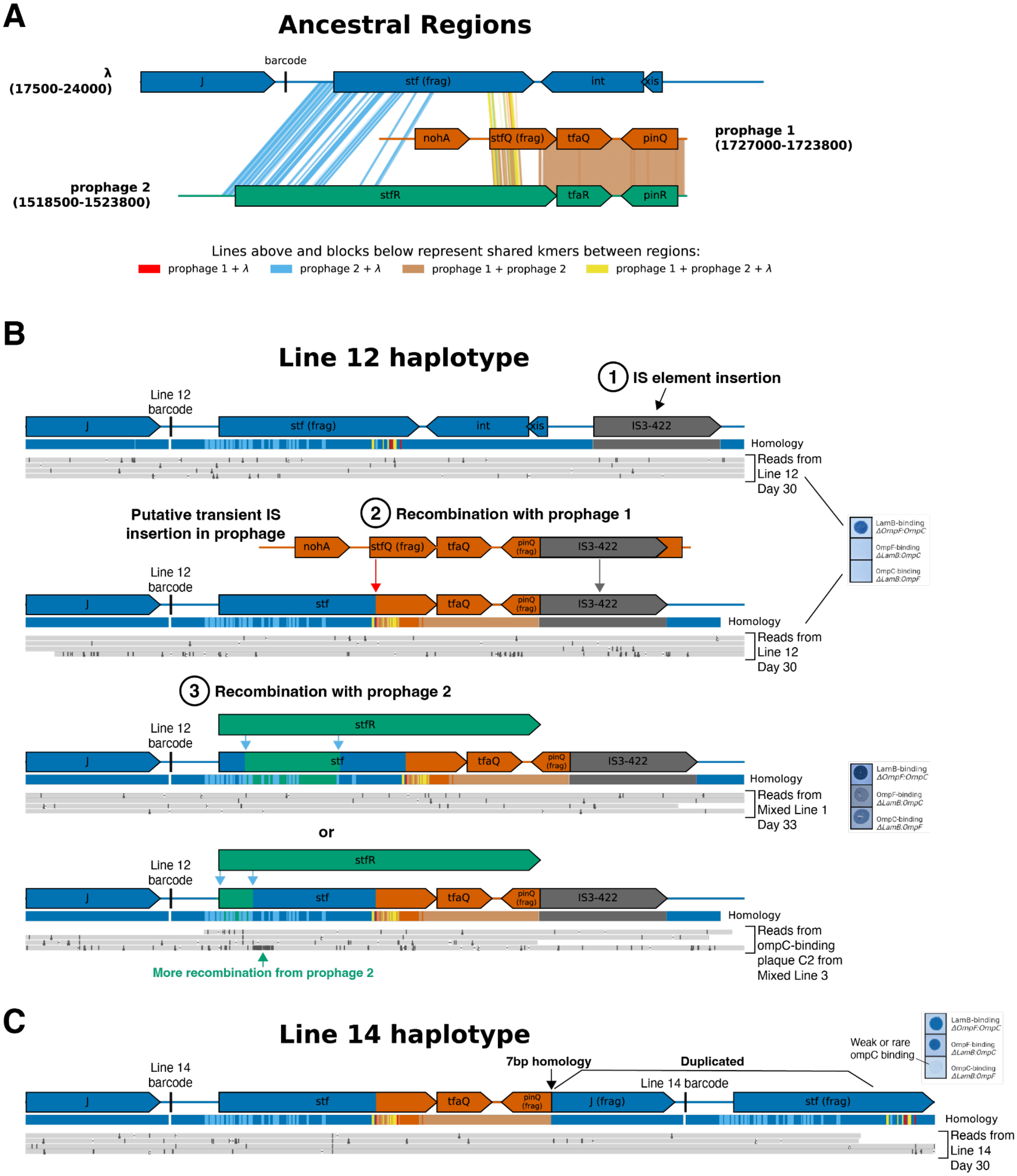


**Fig. S14. Recombination with host prophages. (A)** Ancestral regions sharing homology from λ*cI26* and two host prophages. Lines represent shared 20mers between two or more regions, with tolerance for a single substitution. **(B-C)** Putative haplotypes leading to a reconstituted side tail fiber (*stf*) gene. Below each haplotype, a homology track is colored by the set of regions with homology to the 20mer at each position. Colors for unique matches and shared matches are the same as in the regions and lines in (A), respectively. Below each homology track, we show 4 example long-reads mapping to the region. To the right of these haplotypes, we show representative plaque assays demonstrating OmpC binding in some of the populations these haplotypes were found in. In the “Line 12 haplotype”, we posit a three step process: first, an IS insertion in the λ*cI26* genome; second, recombination with a host prophage that also has an insertion of the same IS (we have not observed this haplotype in sequencing but suspect it was transiently present); and third, recombination with a second host prophage that has homology at the start of *stf*. In the “Line 14 haplotype” it appears a single rare recombination event happened in which the same part of a host prophage recombined into the λ*cI26* genome, duplicating a region in the process.

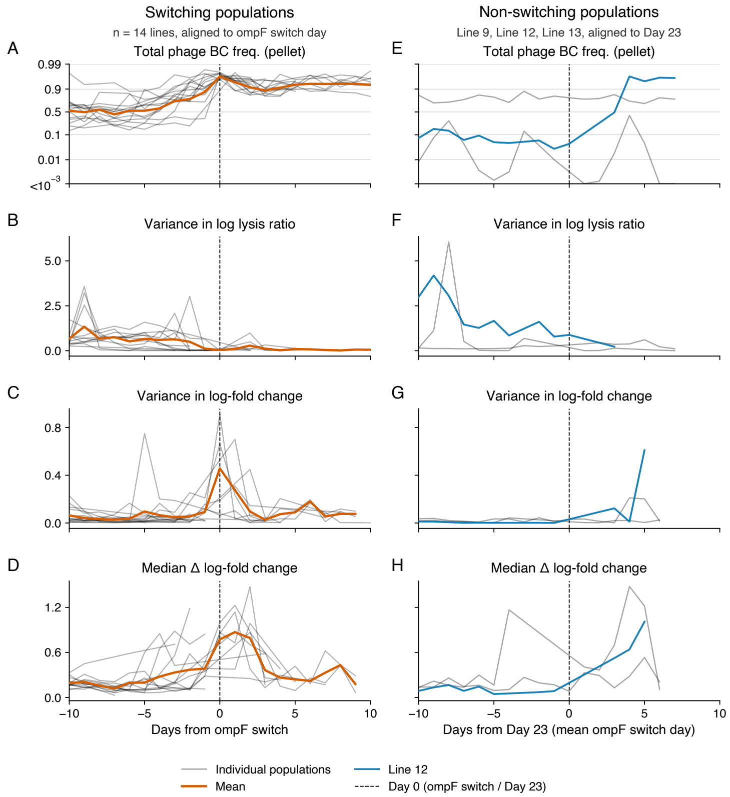


**Fig. S15. Comparison of switching and non-switching lines.** (A-D) are repeated from Fig. 4 for comparison. **(A)** The total phage barcode frequency in the pellet data (a proxy for phage abundance) over time for each population in which an OmpF receptor switch was observed. In panels (A-D), the x axis represents days from the first observation of plaques on a ΔlamBΔompC host. **(B)** The variance in the log lysis ratio of host barcodes over time in OmpF-switching populations (calculated using inverse-variance weighting, among barcodes with at least 30 reads in both the lysate and the pellet data). **(C)** Variance in the log fold change of host barcodes over time in OmpF-switching populations (calculated using inverse-variance weighting, among barcodes with at least 30 reads in the pellet data at both timepoints). **(D)** The median change in log fold change between the previous interval and the current interval among all host barcodes with at least 30 reads in all three timepoints, plotted over time in OmpF-switching populations. **(E-H)** The equivalent plots for non-switching populations, centered on day 23, the mean OmpF switching day. Line 12 is shown in blue to highlight similarities in its dynamics to switching lines near the end of the experiment, when we observed a recombination event that may have allowed weak ompC binding (see “Rare recombination events restore an ancestral phenotype” in the Supplementary Text).

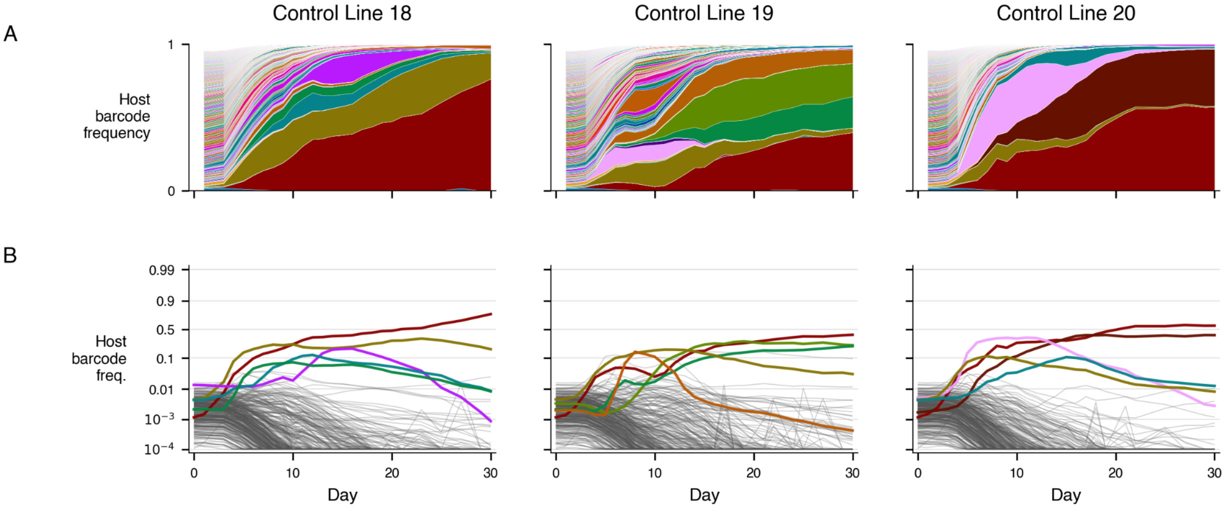


**Fig. S16. Control host population data (Lines 18, 19, and 20). (A)** Stacked frequency of barcoded *E. coli* lineages in the no-phage control **(B)** Frequencies of barcoded *E. coli* lineages. Note the logit scale, meant to reveal both low and high frequency dynamics. The top five barcodes (by maximum frequency) are highlighted.

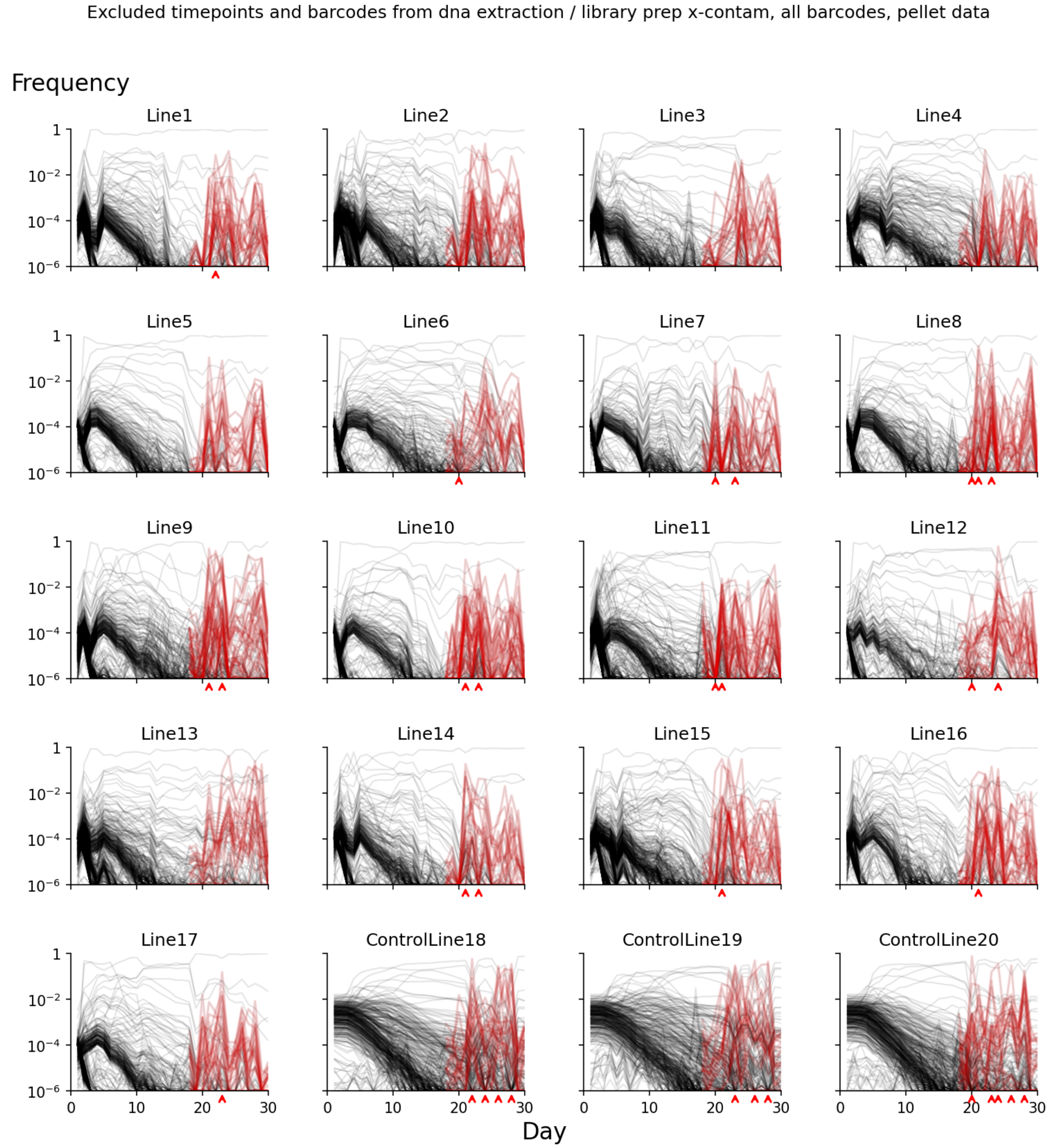


**Fig. S17. Log-frequencies of both host and phage barcodes in the pellet data, with excluded barcodes and timepoints highlighted.** Red lines represent barcodes that were not established (did not have a median frequency of at least 10-4 on Days 7-14 (inclusive) in either the pellet or lysate data) in each line but arose in the data due to library-prep cross contamination in pellet samples from late in the experiment. Red arrows below the axis represent timepoints that were also excluded for excessive cross-contamination in the data.

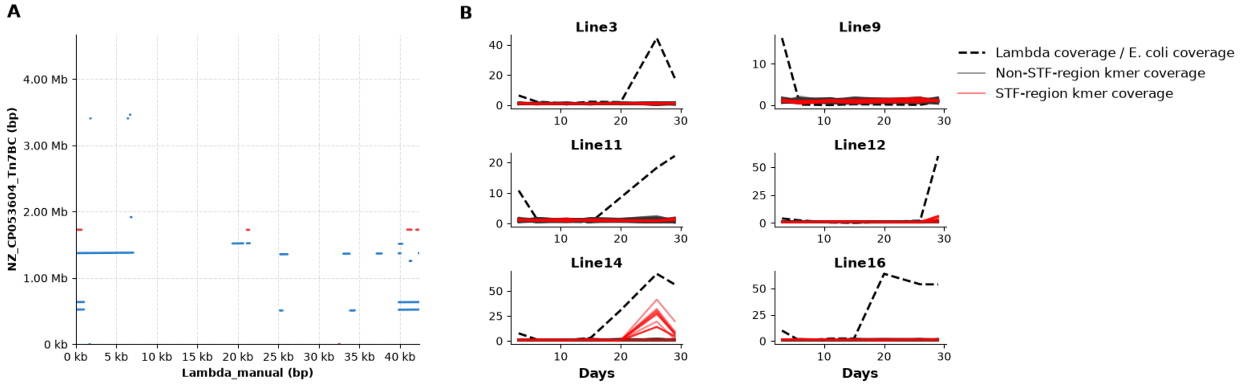


**Fig. S18. Homologous segments between the λ genome and the host *E. coli* genome. (A)** Dot plot showing homology identified by blast (blue/red indicate forward/reverse strand matches). **(B)** Coverage of unique kmers from the *stf* region of prophage 1 from Fig. S14 (1724000-1726000) are shown in red, coverage of other unique kmers in the *E. coli* genome are shown in gray, and the coverage of the phage genome relative to the *E. coli* genome is shown as a dashed line. Note the presence of prophage kmers at high coverage in the last two sequenced timepoints in Line 14 and the last timepoint in Line 12.

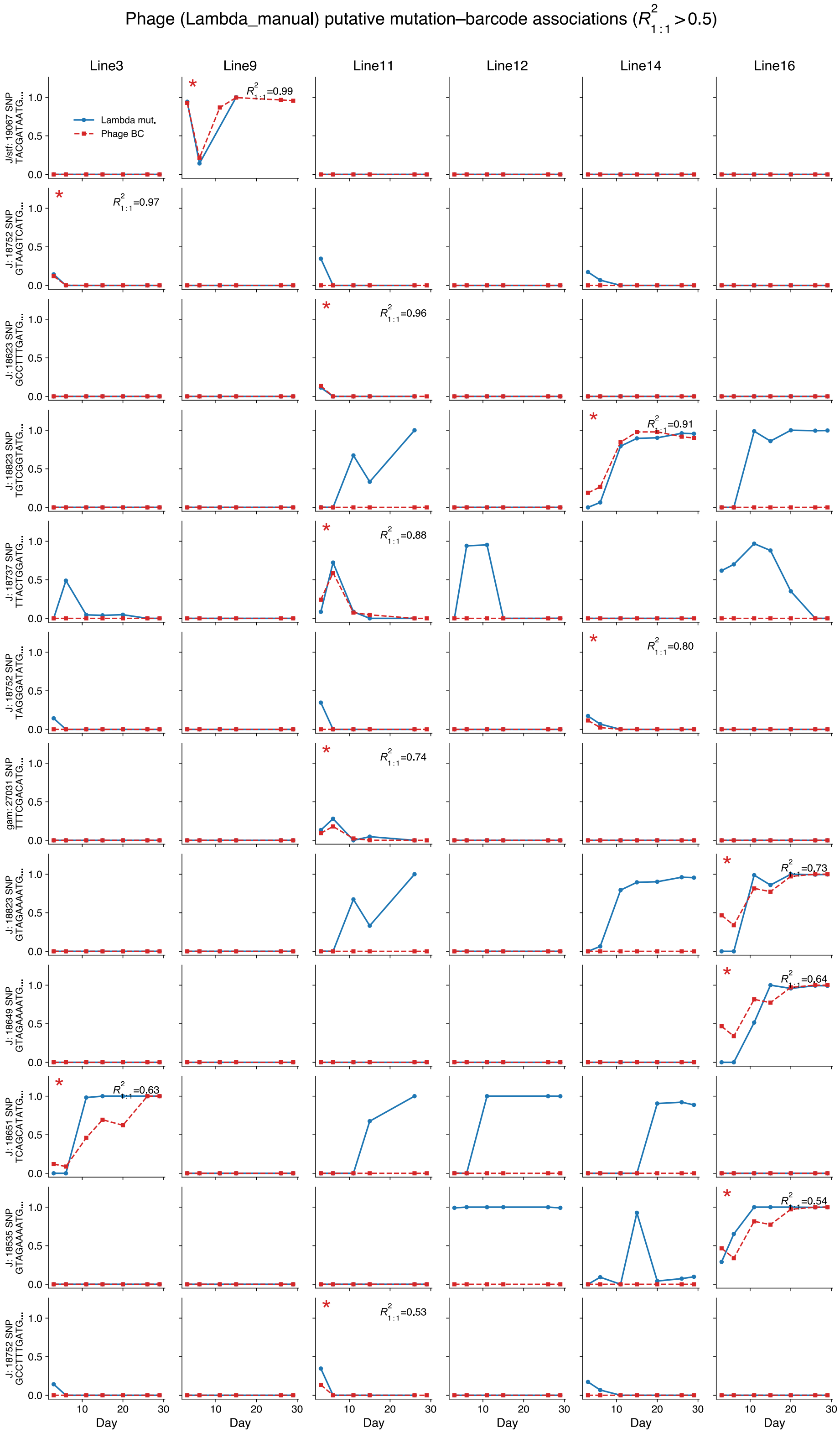


**Fig. S19. Correlations between phage mutations from whole-population sequencing data (blue lines) and barcodes from barcode sequencing data (red dashed lines).** Associations that passed our thresholds for putative association are marked with red asterisks (see Methods).

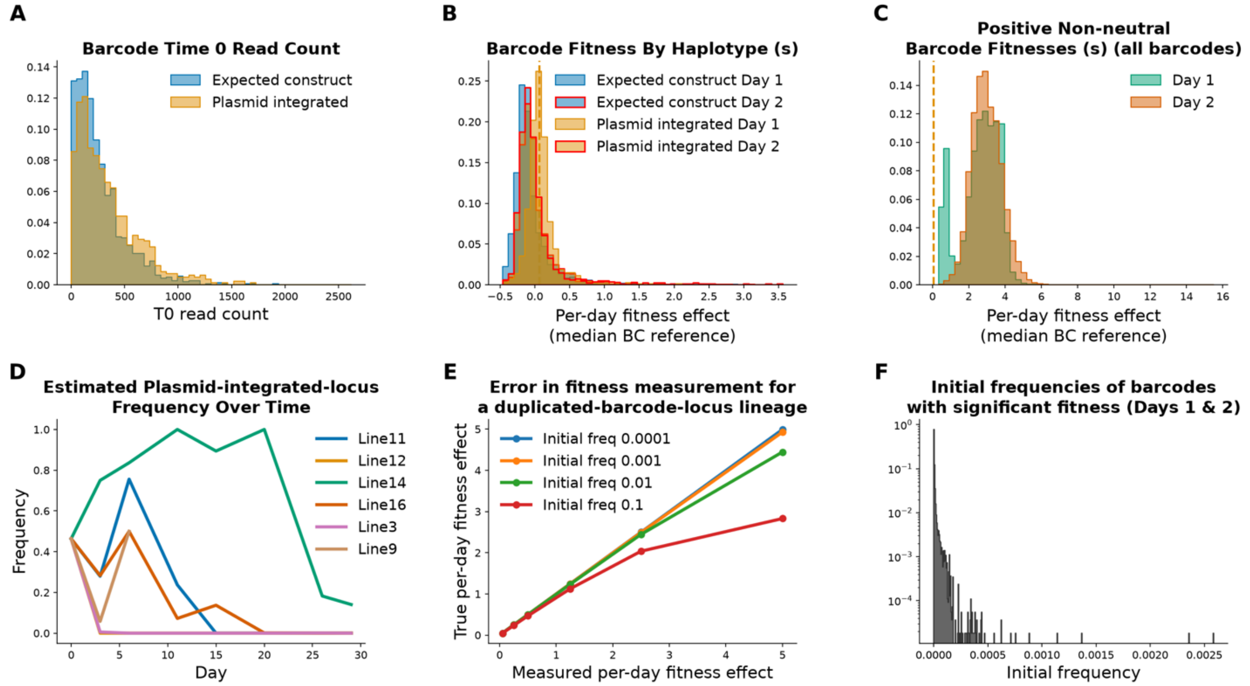


**Fig. S20. Quantification and fitness impact of plasmid-integrated phage during cloning.** **(A)** Read counts at time zero for phage with the expected barcode construct and those with an integrated plasmid **(B)** Per-day fitness distributions for barcodes with the two constructs on days 1 and 2. This is equivalent to the log-fold change values plotted in Fig. 2 (we use fitness here because the median barcode is likely ancestral). **(C)** Positive non-neutral phage barcode per-day fitness on days 1 and 2. The estimated effect of plasmid integration (inferred from the data in (B)) is shown as a dashed orange line both (B) and (C) to emphasize that the non-neutral fitness effects are much larger than the effect of plasmid integration. **(D)** The frequency of the plasmid-integrated construct over time in sequenced populations, based on unique kmer coverage relative to kmers in the rest of the phage genome. **(E)** Simulation results showing the error in fitness effect measurement when a lineage has two copies of a barcode, shown for a range of initial frequencies across a range of true fitness effects. **(F)** The initial frequency of barcodes with significant fitness. Note that based on these values, the presence of duplicated barcodes will not substantially affect our distributions of fitness effects.

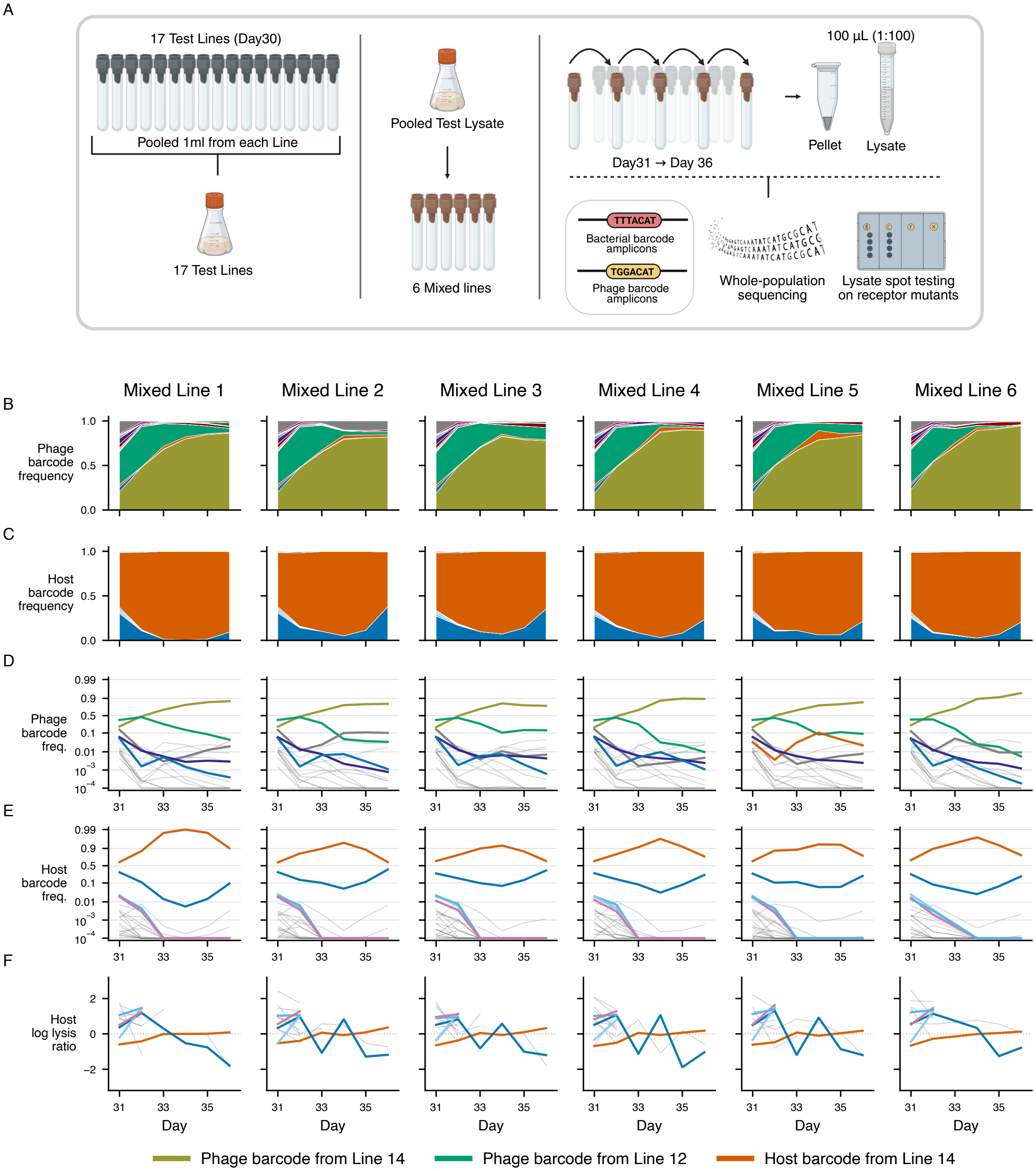


**Fig. S21. Data for the mixed-line experiment (Days 31–36) (A)** Graphical depiction of the mixed-line experiment. **(B-C)** Stacked frequency of barcoded phage and *E. coli* lineages, respectively, for the six mixed lines. **(D-E)** Log-scaled frequencies of barcoded phage and *E. coli* lineages, respectively. As in Fig. 1, frequencies for phage are from using lysate barcode sequencing and frequencies for *E. coli* are from pellet barcode sequencing. **(F)** Log lysis ratios over time. For barcodes that reach >0.2 frequency in an assay and are at >0.1 frequency in only one Day 30 sample, we include the barcode in the legend. Note that the blue host barcode is at high frequency in many of the mixed replicates, so its origin is mixed.

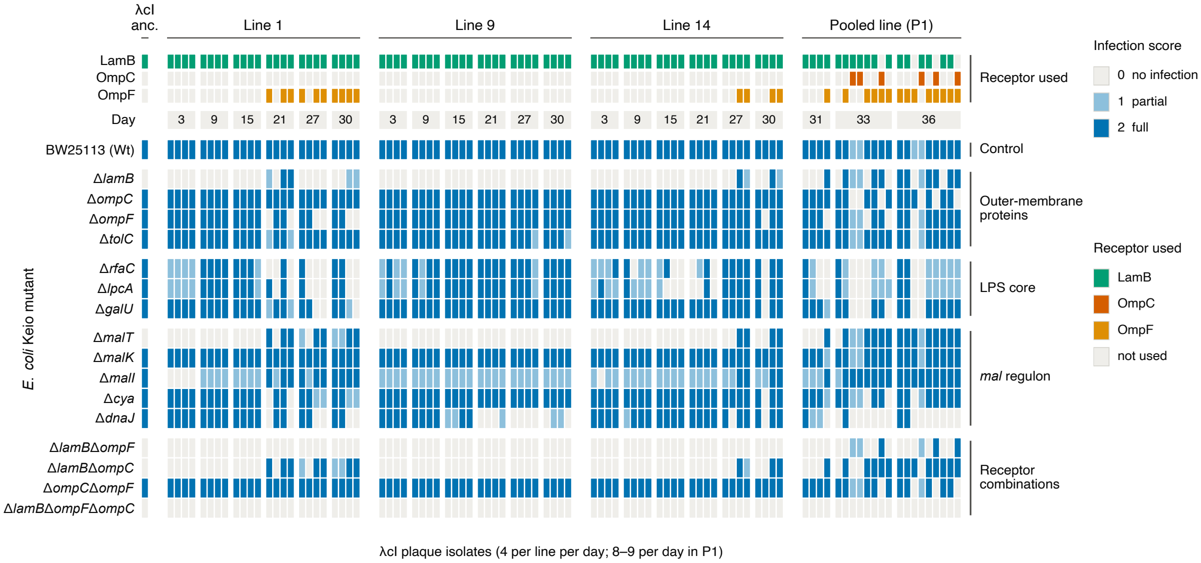


**Fig. S22. Receptor use of evolved λcI isolates across the experimental evolution time course.** Interaction matrix of *E. coli* BW25113 and Keio deletion mutants by individual *λcI* plaque isolates, scored by spot assay. Each column is one plaque isolate: the ancestral *λcI* (left), four isolates per time point from evolutionary Lines 1, 9 and 14 at Days 3, 9, 15, 21, 27 and 30, and isolates from a pooled line (P1, derived by pooling 17 lines after Day 30) at Day 31 (n = 4), Day 33 (n = 8) and Day 36 (n = 9); 93 evolved isolates in total. Each row is a host strain: BW25113 (BW-Wt, wild-type control); single deletions Δ*lamB*, Δ*ompC*, Δ*ompF*, Δ*tolC*, Δ*rfaC*, Δ*lpcA*, Δ*galU*, Δ*malT*, Δ*malK*, Δ*malI*, Δ*cya* and Δ*dnaJ*; double deletions Δ*lamB*Δ*ompF*, Δ*lamB*Δ*ompC* and Δ*ompC*Δ*ompF*; and the triple mutant Δ*lamB*Δ*ompF*Δ*ompC*. Rows are grouped by function (outer-membrane proteins, LPS core, *mal* regulon, receptor combinations). Cell color gives the infection score: light grey, 0 (no infection); pale blue, 1 (partial infection); blue, 2 (full infection). The ancestral λcI uses LamB only. Of the 93 evolved isolates, 62 use LamB alone, 24 use LamB and OmpF, 3 use LamB and OmpC, 3 use OmpC and OmpF, and 1 uses OmpF alone; broadening is therefore predominantly onto OmpF. Four isolates, all from the pooled line at Days 33–36, no longer infect through LamB. Line 9 remains LamB-restricted throughout; Line 1 and Line 14 acquire OmpF use from Days 21 and 27 respectively. No isolate infected Δ*lamB*Δ*ompF*Δ*ompC*, indicating no additional receptor was acquired. Keio mutants were selected from previously identified phage resistance determinants (*55*).

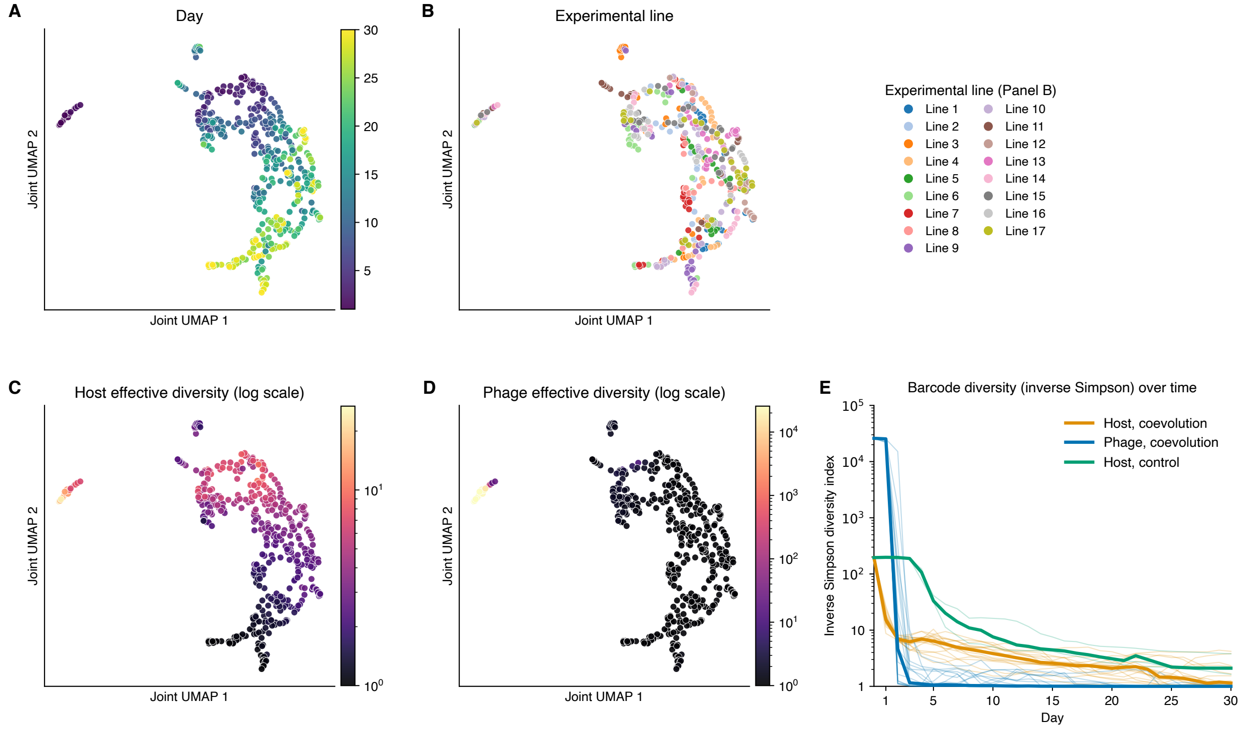


**Fig. S23. Phage lineage diversity declines rapidly, while host diversity remains variable.** Host frequencies from a cellular pellet were paired with phage frequencies from the corresponding lysate. We sorted host and phage barcodes separately from highest to lowest frequency for each sample and then compared, irrespective of barcode identity. The UMAP (uniform manifold approximation and projection) shows the resulting distributions in two dimensions. Host and phage distributions receive equal weight, each contributing half of the squared Hellinger distance between samples. The panels show the same UMAP, colored by **(A)** sampling day, **(B)** experimental line, **(C)** host effective diversity, and **(D)** phage effective diversity. We calculated effective diversity as the inverse Simpson index (see Methods). Panels C and D use logarithmic color scales with different ranges. Points close together generally have similar host and phage frequency distributions. **(E)** Barcode diversity, measured by the inverse Simpson index over time in each condition. Thin lines represent individual populations, and bold lines represent the median.

| Strain | Characteristics | Resistance | Source |
| --- | --- | --- | --- |
| Lambda cI26 (λ cI26) | wild-type phage lambda | - | DOI: 10.1126/science.1214449 |
| NEB10-beta | DH10B derivative | - | New England Biolabs |
| WT-Keio (BW25113) | | - | DOI: 10.1126/science.adi5536 |
| ΔOmpF | KEIO strain | Kanamycin | DOI: 10.1126/science.adi5536 |
| ΔLamB | KEIO strain | Kanamycin | DOI: 10.1126/science.adi5536 |
| ΔOmpC | KEIO strain | Kanamycin | DOI: 10.1126/science.adi5536 |
| ΔOmpFLamB | Derived from KEIO strain | Kanamycin | DOI: 10.1126/science.adi5536 |
| ΔOmpFOmpC | Derived from KEIO strain | Kanamycin | DOI: 10.1126/science.adi5536 |
| ΔOmpF.LamB.OmpC. | Derived from KEIO strain | Kanamycin | DOI: 10.1126/science.adi5536 |
| ΔLamB.OmpC. | Derived from KEIO strain | Kanamycin | DOI: 10.1126/science.adi5536 |
| DATC | Derived from E. coli EC100D $pir^+$ | - | DOI: 10.1038/s41596-024-00988-y |

**Table S1. *E. coli* strains used in this study.**

| Plasmid | Description | Origin of Replication | Selection Marker | Source |
| --- | --- | --- | --- | --- |
| pFAB5615-BarLom | For barcoding Lambda | p15A | Chloramphenicol | this study |
| pFAB5617-LbCas12a | For enriching barcoded Lambda | p15A | Chloramphenicol | https://doi.org/10.1371/journal.pbio.3000877 |
| pRH90 | For barcoding Ecoli | R6K | kanamycin | doi: https://doi.org/10.1101/2025.11.24.690285 |
| pTNS2 | For barcoding Ecoli | R6K | kanamycin | doi: https://doi.org/10.1101/2025.11.24.690285 |

**Table S2. Plasmids used in this study.**

| Primer Name | Sequence (5′ → 3′) | Application |
| --- | --- | --- |
| oFAB3137 | NNNNNNNNNNCATNNNNNNNcgtacgctgcaggtcgacggg | construct pFAB5615-BarLom |
| oFAB3099 | cctcgtggacatctgtgaaaatatcgcccgc | construct pFAB5615-BarLom |
| oFAB3100 | AAACagcgttaacttccggagccacaccggtgA | construct pFAB5617-Cas12 |
| oFAB3101 | AGCATcaccggtgtggctccggaagttaacgct | construct pFAB5617-Cas12 |
| oFAB3102 | AAACcgttgcaaatgatcgatgcatagcgattA | construct pFAB5617-Cas12 |
| oFAB3103 | AGCATaatcgctatgcatcgatcatttgcaacg | construct pFAB5617-Cas12 |
| oFAB3121 | tccgcacgcatctggaataa | To QC pFAB5615-BarLom |
| oFAB3122 | CACGCAGGCTCTCATAGTGA | To QC pFAB5615-BarLom |
| oFAB3115 | AGATccgcacttgcggtgacagtcactccggcGTTTCAAAGATTAAA | construct pFAB5617-Cas12 |
| oFAB3116 | ATTATTTAATCTTTGAAACgccggagtgactgtcaccgcaagtgcgg | construct pFAB5617-Cas12 |
| oFAB3117 | TAATTTCTACTAAGTGTAGATcggtgggctattttcaagtgaaaccgggG | construct pFAB5617-Cas12 |
| oFAB3118 | GAAACcccggtttcacttgaaaatagcccaccgATCTACACTTAGTAGAA | construct pFAB5617-Cas12 |
| oFAB3200 | GGAGCCATCTGCGCGG | To QC Tn7 barcode insertion |
| oFAB3201 | GAGCAGATGCTGTCTCAGGAC | To QC Tn7 barcode insertion |

**Table S3. Primers used in this study.**
